# *ssg*, encoding a putative glycosyltransferase, is a determinant of Pbunavirus susceptibility in *Pseudomonas aeruginosa*

**DOI:** 10.64898/2026.12.15.774261

**Authors:** Ikram Qaderi, Hanjeong Harvey, Lori L. Burrows

## Abstract

Lipopolysaccharide (LPS) is a receptor for many bacteriophages, yet how specific defects in LPS biosynthesis affect phage susceptibility remains poorly understood. Using a *Pseudomonas aeruginosa* host lacking type IV pili and both O-antigen polysaccharides, we isolated six phages, including four Pbunaviruses. Resistance mapping and complementation implicated *galU* and *ssg* in Pbunavirus susceptibility, with *ssg* encoding a putative glycosyltransferase whose exact role in LPS biosynthesis remains uncharacterized. Although Δ*ssg* and Δ*galU* showed similar reactivity with available core-specific monoclonal antibodies, their LPS differed in electrophoretic migration, and the mutants exhibited distinct phage susceptibility profiles, implying differences in LPS architecture. Notably, the Pbunavirus Arkell formed plaques on Δ*galU*, which is predicted to produce more extensively truncated LPS, but not on Δ*ssg* or Δ*wzy*. Neither loss of individual O-antigen polysaccharides nor the apparent extent of LPS truncation reliably predicted susceptibility across the tested mutants. Comparative sequence analyses identified three tandem repeat modules in Pbunavirus tail fibres, although module classes did not correlate consistently with host range. An Arkell P466S variant was associated with altered plaque morphology and host compatibility, forming clear plaques on Δ*galU* but no detectable plaques on wild-type PAO1. However, neither the P466S variant or parental Arkell lineage could infect Δ*ssg*. Together, these findings identify *ssg* as a determinant of Pbunavirus susceptibility and demonstrate that both bacterial LPS architecture and phage tail-fibre variation contribute to phage–host compatibility.

**IMPORTANCE:** Phages are being explored as alternatives or complements to antibiotics for multidrug-resistant *Pseudomonas aeruginosa* infections, but bacterial resistance can limit their effectiveness. Lipopolysaccharide is a common phage target, yet predicting how changes in LPS biosynthesis affect phage susceptibility remains challenging. We found that loss of *ssg*, whose exact role in lipopolysaccharide biosynthesis remains unclear, conferred resistance to all lipopolysaccharide-targeting phages tested, whereas some mutants producing more extensively truncated lipopolysaccharide species remained susceptible. These findings demonstrate that lipopolysaccharide structure, rather than the extent of truncation alone, determines phage susceptibility. Understanding how different structural alterations affect phage infection could inform phage cocktail design and reveal vulnerabilities associated with phage resistance that could be exploited therapeutically.

## INTRODUCTION

Bacteriophages (phages) initiate infection by binding to specific structures on the bacterial cell surface (1). Bacteria can evade infection by losing or modifying these receptors, but such changes can also alter susceptibility to other phages or impose fitness costs (2, 3). Understanding how bacterial surface variation influences phage infection is therefore important for defining resistance mechanisms and the determinants of phage host range.

In *Pseudomonas aeruginosa*, type IV pili (T4P) and lipopolysaccharide (LPS) are common phage receptors (1, 3). LPS consists of lipid A, a core oligosaccharide divided into conserved inner and more variable outer regions, and a distal O-antigen polysaccharide (4). *P. aeruginosa* produces two major O-antigen polysaccharides that can be co-expressed on the same cell: the O-specific antigen (OSA), a heteropolymer of three to five sugars (**Figure 1A**), and the common polysaccharide antigen (CPA), a homopolymer of D-rhamnose (**Figure 1B**) (4).

**Figure 1.**
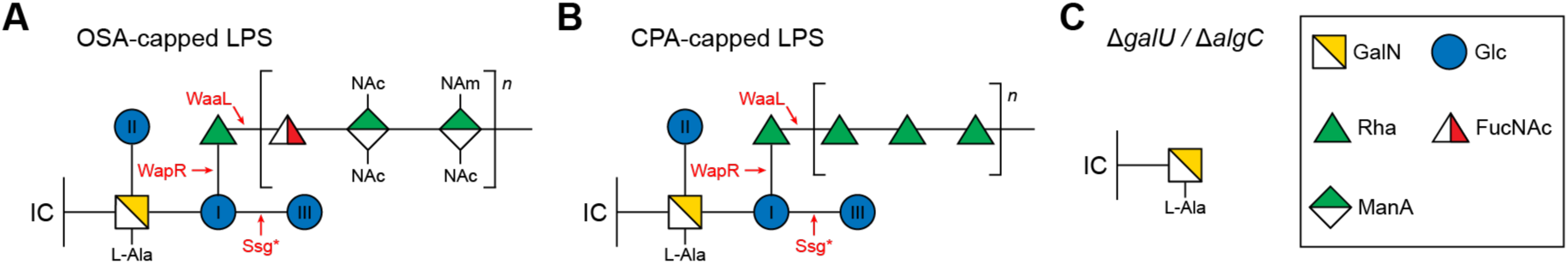
Schematic representations of OSA-capped, CPA-capped, and truncated LPS structures. **A.** OSA-capped LPS. **B.** CPA-capped LPS. **C.** Truncated LPS associated with the Δ*galU* and Δ*algC* mutants. The inner core (IC) is indicated. Proposed biosynthetic steps involving WapR, WaaL, and Ssg are shown in red in panels **A** and **B**. Asterisks denote proposed enzyme assignments that have not been experimentally confirmed. Sugar symbols represent the indicated monosaccharides, as defined in the legend. GalN, galactosamine; Glc, glucose; Rha, rhamnose; Ala, alanine; FucNAc, N-acetyl-D-fucosamine; ManA, mannuronic acid.

Whereas T4P and OSA vary substantially among strains, CPA and the LPS core are comparatively conserved (4–6), making them potentially attractive targets for phages with broader strain coverage and possible therapeutic applications.

Evidence for CPA as a potential phage receptor remains limited. To our knowledge, A7 is the only phage reported to recognize CPA, although it does not infect the strain from which the polysaccharide was purified. This proposed interaction is supported by A7’s ability to hydrolyze purified D-rhamnan and the reduction in plaque formation on a sensitive host following incubation with the same preparation. However, the role of CPA in A7 recognition has not been genetically validated (7). In contrast, several phages have been implicated in LPS core recognition through the isolation and characterization of resistant mutants carrying defects in core biosynthesis (8–13). Although these findings establish the importance of the core for infection, they do not necessarily define the specific structural features recognized by each phage. Because LPS is assembled through sequential glycosyltransferase reactions, individual mutations in core biosynthesis components can simultaneously alter multiple structural features (14). Notably, the configuration of the completed outer core influences whether O-antigen ligation can subsequently occur, so defects in core assembly can also affect O-antigen presentation (15). Consequently, impaired infection of an LPS biosynthesis mutant does not, by itself, distinguish direct recognition of a particular LPS structure from indirect effects of altered LPS assembly.

Several Pbunaviruses have been associated with LPS-dependent infection (16, 17), but the structures they recognize have been assigned inconsistently across studies (10, 18–20). For example, phage E217 was reported to recognize the OSA, with receptor binding attributed to its tail fibres (19). Studies of other Pbunaviruses have inferred LPS dependence from impaired infection of mutants such as Δ*galU* and Δ*algC*, which exhibit extensive LPS truncation and lack O-antigen (**Figure 1C**) (21, 22). These phenotypes establish that an intact LPS biosynthetic pathway is important for infection but do not identify the LPS features required. A recent study proposed a more specific mechanism in which an L-rhamnose residue in the LPS core, added by the α-1,3-rhamnosyltransferase WapR, serves as the receptor for Pbunaviruses (**Figure 1A**) (15, 20). In a resistant PA14 background, deletion of *waaL*, which encodes the O-antigen ligase (23), restores phage susceptibility by exposing the L-rhamnose-containing core, whereas additional deletion of *wapR* abolishes it. These findings implicate the WapR-dependent core structure in infection and are consistent with a role for L-rhamnose in phage recognition. However, *wapR* deletion also removes glucose residues Glc^I^ and Glc^III^ from the capped core, in addition to L-rhamnose (15). Thus, the loss of infection could reflect a requirement for direct recognition of L-rhamnose or another core structure containing this residue. Whether disruption of other core biosynthesis steps similarly affects Pbunavirus infection requires further investigation.

Variation in phage receptor-binding proteins may contribute to differences in LPS-dependent infection. Tail fibres mediate receptor binding, and previous experimental evolution and tail-fibre swapping studies in Pbunaviruses have linked variation in these proteins to altered infection of hosts with different LPS structures (20, 24). However, whether tail-fibre variation influences infection across strains carrying distinct LPS biosynthesis defects has not been established.

Mutations in *galU* and *ssg*, two genes implicated in LPS core biosynthesis, have been associated with resistance to LPS-dependent phages (10, 12, 20, 25, 26). *galU* encodes UDP-glucose pyrophosphorylase, which produces UDP-glucose required for LPS core assembly (14). Loss of *galU* produces deep-rough LPS lacking outer-core glucoses and O-antigen (**Figure 1C**) (27). In contrast, *ssg* (PA5001) encodes a putative glycosyltransferase implicated in outer-core biosynthesis, potentially through the addition of the glucose residue Glc^III^ (**Figure 1A**), although this activity has not been experimentally demonstrated in *P. aeruginosa* (14, 28). Disruption of *ssg* has also been associated with resistance to several LPS-dependent phages from multiple genera, including JG004, K8, PaP1, and Paride, but the corresponding LPS alterations remain unresolved (10, 12, 25, 26). Comparing phage susceptibility in Δ*galU* and Δ*ssg* backgrounds therefore provides an opportunity to determine whether distinct defects in LPS core biosynthesis differentially affect Pbunavirus infection.

To address this question, we isolated four Pbunaviruses on a host lacking T4P and O-antigen polysaccharides, identified genetic determinants of phage resistance, and compared susceptibility across LPS biosynthesis mutants. Despite similar antibody-recognition profiles, Δ*ssg* and Δ*galU* displayed distinct LPS profiles and differed in phage susceptibility. Notably, although the *galU* mutant is predicted to produce more extensively truncated LPS, Pbunavirus Arkell infects Δ*galU* but not Δ*ssg*. Furthermore, selection on Δ*galU* yielded an Arkell tail-fibre variant associated with altered plaque morphology and host range. This variant formed plaques on Δ*galU* but not Δ*ssg*, indicating that the variant did not overcome the infection block associated with the *ssg* mutation. These findings identify *ssg* as a determinant of susceptibility to the Pbunaviruses examined and demonstrate that distinct LPS biosynthesis defects can differentially affect phage infection. More broadly, these findings show that LPS truncation alone is a poor predictor of phage susceptibility and that phage susceptibility patterns can reveal key functional differences between LPS core structures.

## RESULTS

### Enrichment on a T4P- and O-antigen-deficient host yields Phikzviruses and Pbunaviruses

We enriched environmental sewage samples using a *P. aeruginosa* PAO1 mutant lacking the major pilin (*pilA*) and both O-antigen polysaccharides, OSA and CPA (Δ*pilA* Δ*wbpH* Δ*wzm*; hereafter, Δ*pilA* ΔO-antigen). Six phages were isolated: Ward, Macklin (29), Norfolk, Binkley, Arkell, and Whitton. Genome sequencing and classification using taxMyPhage (v0.1.6) (30) assigned Ward and Macklin to the genus Phikzvirus and Norfolk, Binkley, Arkell, and Whitton to the genus Pbunavirus (**Figure 2A**). Their closest sequenced relatives were PA7 (Ward; 94.7% average nucleotide identity [ANI]), phiKZ (Macklin; 96.1% ANI), 14-1 (Norfolk; 93.3% ANI), SN (Binkley; 96.8% ANI), KPP12 (Arkell; 95.8% ANI), and Victoria (Whitton; 94.1% ANI). Using an ANI threshold of <95% for species-level classification (31), Ward, Norfolk, and Whitton are putative new species within their respective genera.

**Figure 2.**
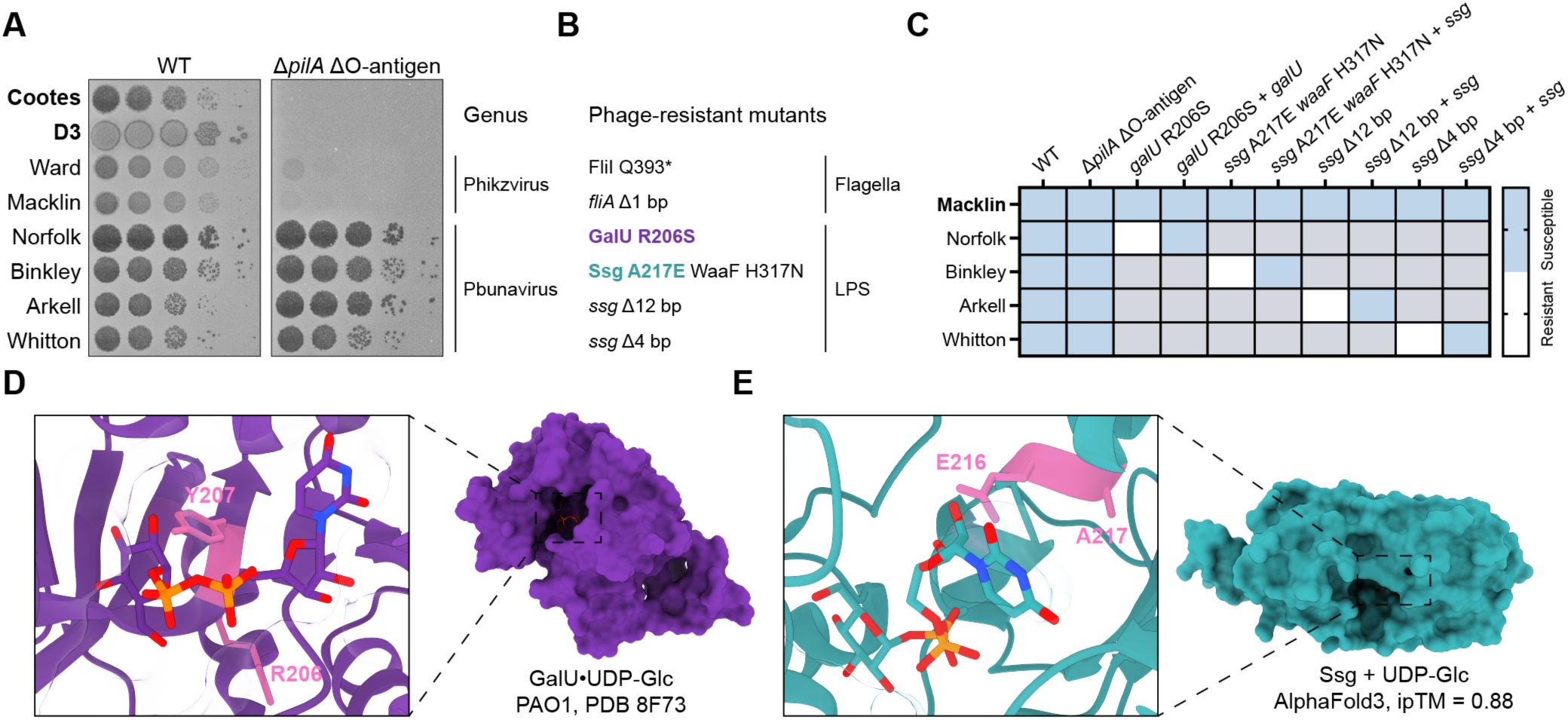
Resistance mapping identifies LPS biosynthesis genes associated with Pbunavirus susceptibility. **A.** (Left) Plaque assays showing infectivity of six phages isolated from sewage (Ward, Macklin, Norfolk, Binkley, Arkell, and Whitton) on WT PAO1 and the Δ*pilA* ΔO-antigen enrichment host. Cootes, a T4P-dependent phage, and D3, an OSA-dependent phage, were included as receptor controls. (Right) Genus assignments are indicated for each phage. Plaque assays are representative of two independent experiments. **B.** Mutations identified in spontaneous phage-resistant isolates in the Δ*pilA* ΔO-antigen background, grouped by their association with flagellar or LPS biosynthesis. The missense substitutions GalU R206S and Ssg A217E are highlighted in purple and teal, respectively. **C.** Phage susceptibility of resistant isolates complemented with an EV or the corresponding WT gene (*galU* or *ssg*). Macklin was included as a positive control for infection. Grey indicates combinations that were not tested. Plaque assays used to generate the heat map are shown in **Supplementary Figure S2**. **D.** Surface representation of the experimentally determined PAO1 GalU structure bound to UDP-glucose (PDB 8F73), with R206 and the adjacent residue Y207 highlighted in pink. Y207 is predicted to interact with the ligand, as shown in the inset. **E.** Surface representation of the AlphaFold3-predicted (36) Ssg model with UDP-glucose, showing A217 and the adjacent residue E216 highlighted in pink. E216 is predicted to interact with the ligand, as shown in the inset. The predicted complex has an ipTM score of 0.88. The AlphaFold3 model coloured by pLDDT and the PAE plot, visualized using UCSF ChimeraX (59), are shown in **Supplementary Figure S8**.

We next compared plaque formation on wild-type (WT) PAO1 and the Δ*pilA* ΔO-antigen enrichment host, using the T4P-dependent phage Cootes (5) and the OSA-dependent phage D3 (32) as receptor controls. As expected, neither control phage produced detectable plaques on the enrichment host (**Figure 2A**). All four Pbunaviruses formed plaques at comparable levels on the enrichment host and WT PAO1, whereas Ward and Macklin showed an approximately 1,000-fold reduction in plaquing on the enrichment host versus WT (**Figure 2A**). Thus, loss of T4P, OSA, and CPA did not measurably reduce Pbunavirus plaquing under the conditions tested but substantially reduced plaque formation by the two Phikzviruses.

### Resistance mapping implicates LPS biosynthesis in Pbunavirus susceptibility and flagellar biosynthesis in Phikzvirus susceptibility

To identify host factors associated with susceptibility to the six phages, we isolated and sequenced one spontaneous resistant mutant for each phage. Variants were identified by comparing each genome with that of the corresponding parental strain using breseq (v0.39.0) (33).

The two Phikzvirus-resistant isolates carried mutations affecting flagellar biosynthesis (**Figure 2B; Supplementary Table S1**). The Ward-resistant isolate had a nonsense mutation in *fliI* (Q393*), predicted to truncate FliI after residue 392 of 451. The Macklin-resistant isolate carried a single-base-pair deletion in *fliA* at approximately two-thirds of the coding sequence, predicted to cause a frameshift. Given previous reports implicating T4P and flagella in Phikzvirus infection (34), we tested Macklin infection of strains lacking the major pilin (Δ*pilA*) or flagellin (Δ*fliC*). Plaquing was reduced on both single mutants and undetectable on the Δ*pilA* Δ*fliC* double mutant (**Supplementary Figure S1**), supporting contributions from both appendages to efficient Macklin infection. Because we chose to focus on LPS-associated susceptibility in Pbunaviruses, we did not further investigate the Phikzvirus isolates.

All four Pbunavirus-resistant isolates carried mutations in genes associated with LPS biosynthesis (**Figure 2B; Supplementary Table S1**). The Norfolk-resistant isolate contained a *galU* missense mutation (R206S). The Binkley-resistant isolate carried mutations in both *ssg* (A217E) and *waaF* (H317N). The Arkell-resistant isolate contained a 12-bp deletion spanning the annotated *ssg* start codon and adjacent upstream intergenic sequence, while the Whitton-resistant isolate carried a 4-bp deletion within the *ssg* coding sequence predicted to cause a frameshift at codon 61 of 318.

The identification of distinct *ssg* mutations in three independently selected resistant isolates using three separate Pbunavirus phages highlighted *ssg* as a candidate determinant of susceptibility. Identification of a *galU* mutation in the Norfolk-resistant isolate suggested that additional steps in LPS biosynthesis may also influence Pbunavirus susceptibility.

### Complementation supports roles for *galU* and *ssg* in Pbunavirus susceptibility

To assess whether *galU* and *ssg* contributed to the observed resistance phenotypes, we complemented the Norfolk-resistant isolate with WT *galU* and the Binkley-, Arkell-, and Whitton-resistant isolates with WT *ssg*. The Phikzvirus Macklin was included as a positive control for infection. Each complemented strain was compared with its corresponding empty-vector (EV) control. In all four backgrounds, complementation restored susceptibility to the initial selecting phage to levels observed for the WT strain, whereas the EV controls remained resistant (**Figure 2C; Supplementary Figure S2**). Notably, expression of WT *ssg* restored Binkley susceptibility despite the presence of the *waaF* H317N mutation in this isolate. This result supports a contribution of *ssg* to the Binkley-resistance phenotype, although it does not establish whether the *waaF* mutation has an additional effect.

Among the resistance-associated mutations, GalU R206S and Ssg A217E were the only missense substitutions identified in *galU* and *ssg*. We examined the conservation of GalU R206 and Ssg A217 within their respective protein families and their positions relative to predicted ligand-binding regions. GalU R206 was conserved in approximately 98% of the 4,764 UDP-glucose pyrophosphorylase sequences examined and lies within the G-R-Y motif (residues 205– 207). Ssg A217 was conserved in 34 of 35 sequences from its protein family, with no acidic residue observed at this position (**Supplementary Figure S3; Supplementary File F1**). In the experimentally determined PAO1 GalU structure bound to UDP-glucose (PDB 8F73) (35) and the AlphaFold3 (36) model of Ssg with UDP-glucose, both substitution sites were buried and oriented away from the ligand (**Figure 2D,E**). However, each site was near a predicted ligand-contacting residue: Y207 in GalU and E216 in Ssg. These observations place both substitutions near predicted ligand-binding regions but do not establish their effects on protein activity.

Together, the complementation results support roles for *galU* and *ssg* in susceptibility to the tested Pbunaviruses. Although Ssg is a putative glycosyltransferase implicated in LPS outer-core biosynthesis (14), its biochemical activity and specific contribution to LPS assembly remain uncharacterized. To investigate how loss of Ssg affects LPS structure, we compared LPS from the Δ*ssg* mutant with that of other defined LPS biosynthesis mutants.

### Δ*ssg* and Δ*galU* produce distinct LPS species

Whole-cell lysates from WT PAO1 and defined LPS truncation mutants were probed with monoclonal antibodies recognizing distinct features of PAO1 O5 LPS (37, 38). The strain panel included Δ*wzm*, which lacks CPA (39); Δ*wbpH*, which lacks OSA (40); Δ*galU*, a deep-rough mutant (27); Δ*ssg*; and Δ*wzy*, which accumulates a core-plus-one glycoform containing a single OSA repeat linked to the core (41) (**Figure 3A,B**). We used three antibodies: 5c-7-4, which recognizes a proximal-core epitope centred on D-galactosamine; 5c-101, which recognizes the completed outer core containing terminal glucose Glc^IV^, added by WapB; and 18-19, which recognizes the core-plus-one OSA glycoform (37, 38).

**Figure 3.**
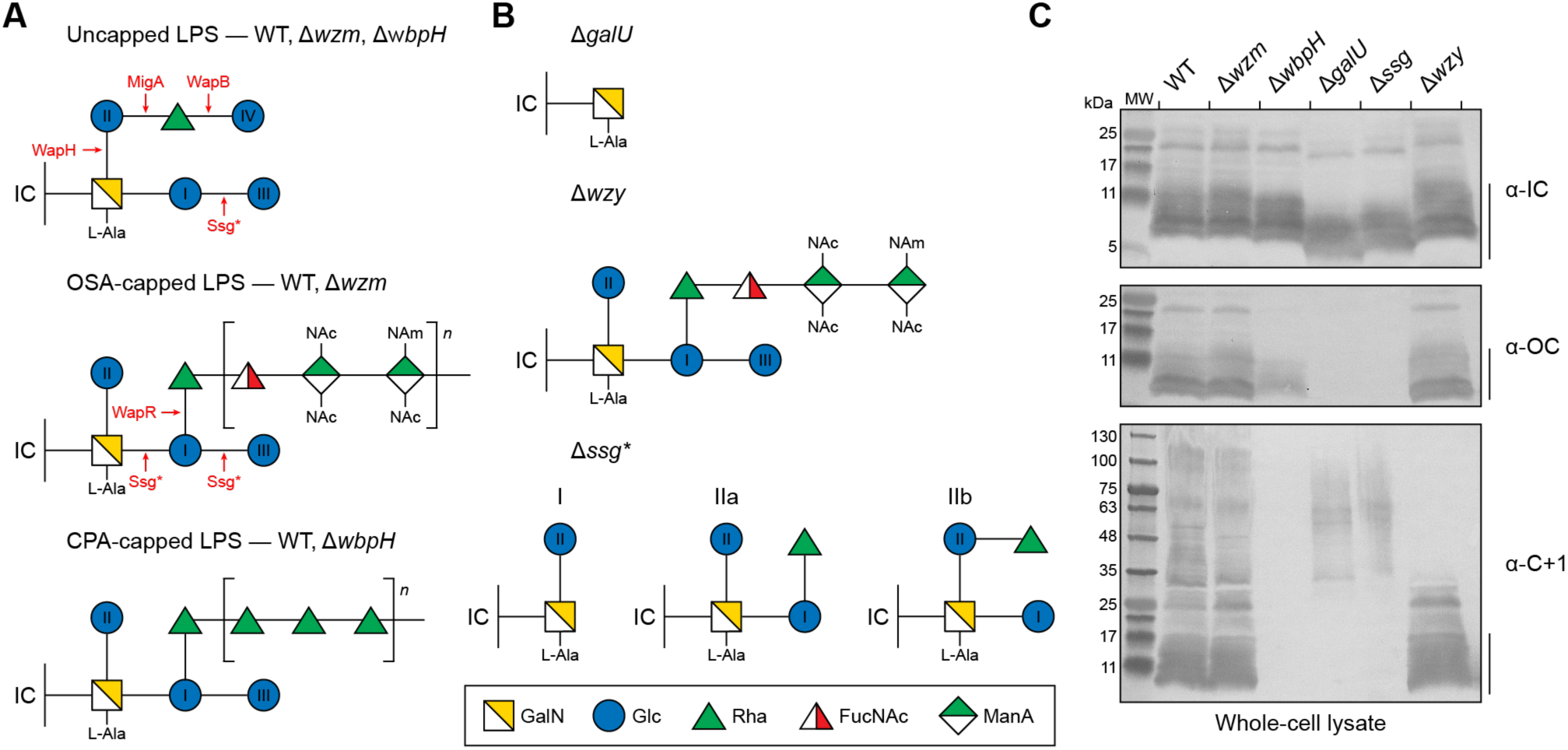
Δ*ssg* and Δ*galU* produce distinct LPS species. **A.** Schematic representations of uncapped, OSA-capped, and CPA-capped LPS. The inner core (IC) is indicated. The established or proposed (asterisks) steps in LPS biosynthesis associated with WapH, MigA, WapB, Ssg, and WapR are shown in red. **B.** Schematic representations of known or proposed LPS structures associated with the indicated LPS biosynthesis mutants. The Δ*galU* and Δ*wzy* structures reflect their known LPS defects (27, 41). Models I, IIa, and IIb illustrate proposed consequences of *ssg* deletion in different LPS contexts: model I depicts a capped core lacking Glc^I^; model IIa depicts a capped core lacking Glc^III^; and model IIb depicts an uncapped core lacking Glc^III^. Sugar symbols represent the indicated monosaccharides, as defined in the legend. GalN, galactosamine; Glc, glucose; Rha, rhamnose; Ala, alanine; FucNAc, N-acetyl-D-fucosamine; ManA, mannuronic acid. **C.** Immunoblot analysis of whole-cell lysates from WT PAO1 and LPS biosynthesis mutants probed with monoclonal antibodies 5c-7-4, 5c-101, and 18-19, which recognize the proximal core, completed outer core (OC), and core-plus-one (C+1) glycoforms, respectively (37). Vertical lines to the right of each antibody panel indicate the proposed LPS core species. Although Δ*ssg* and Δ*galU* show similar antibody-recognition profiles, LPS from Δ*ssg* migrates more slowly than LPS from Δ*galU*. Blots are representative of two independent experiments.

5c-7-4 detected its target epitope in all strains, including Δ*galU* and Δ*ssg*, indicating that this proximal-core epitope remains intact in both mutants (**Figure 3C**). However, LPS from Δ*galU* and Δ*ssg* migrated faster than LPS from the other strains. When the two mutants were compared side by side, LPS from the *ssg* mutant migrated slower than LPS from Δ*galU*. This difference suggests that these mutants produce LPS species with distinct electrophoretic mobilities but does not identify the underlying chemical or structural differences.

No 5c-101-reactive species were detected in whole-cell lysates from either Δ*galU* or Δ*ssg*, indicating that the completed outer-core epitope recognized by this antibody was absent from both mutants (**Figure 3C**). Furthermore, neither mutant showed the core-plus-one reactivity detected by 18-19 in Δ*wzy,* consistent with the absence of ligated O-antigen in both mutants.

Thus, Δ*ssg* and Δ*galU* showed similar antibody-recognition profiles across the epitopes tested, despite differences in electrophoretic mobility that imply distinct configurations.

### Norfolk and Arkell exhibit different plaquing phenotypes on LPS biosynthesis mutants

To determine whether the comparable antibody-recognition profiles of the *ssg* and *galU* mutants corresponded to similar phage-susceptibility phenotypes, we selected Norfolk and Arkell as representative phages whose resistance phenotypes were associated with mutations in *galU* and *ssg*, respectively. We compared their ability to form plaques on WT PAO1 and the same LPS mutant panel: Δ*wzm*, Δ*wbpH*, Δ*galU*, Δ*ssg*, and Δ*wzy* (**Figure 4A**). The T4P-dependent phage Cootes and OSA-dependent phage D3 served as receptor controls and showed the expected susceptibility patterns.

**Figure 4.**
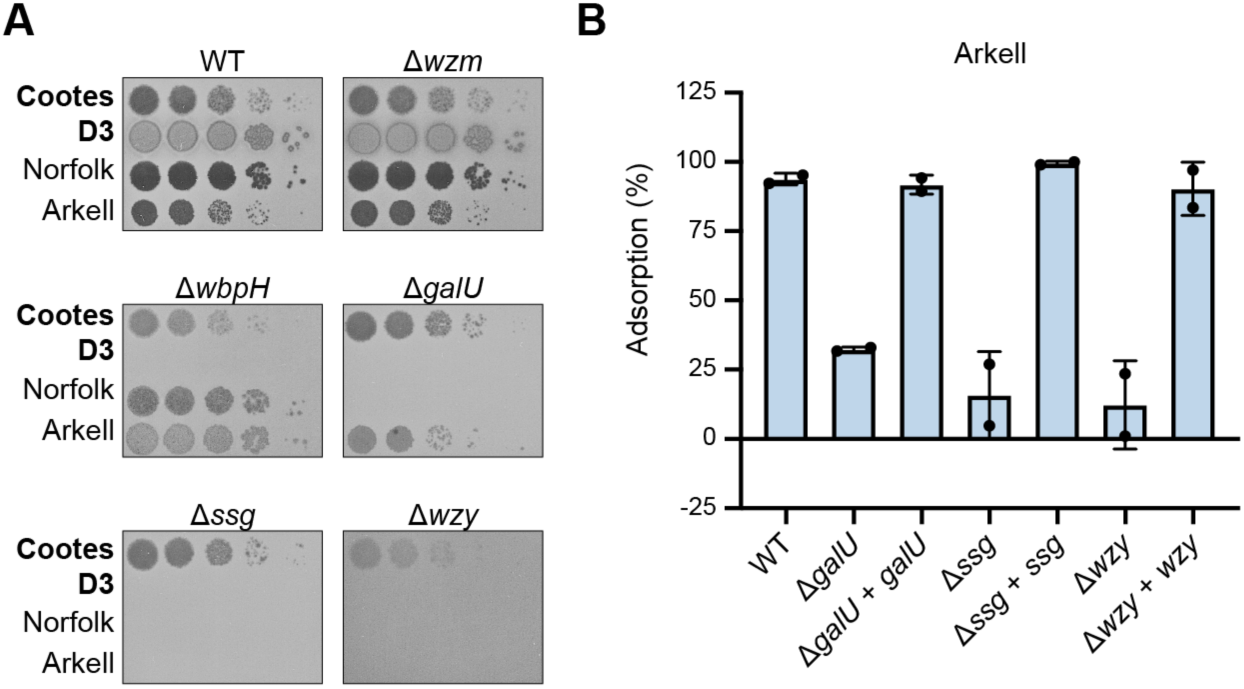
LPS biosynthesis mutations differentially affect Pbunavirus infection. **A.** Plaque assays showing infectivity of Norfolk and Arkell on WT PAO1 and LPS biosynthesis mutants. Cootes, a T4P-dependent phage, and D3, an OSA-dependent phage, were included as receptor controls. Both Pbunaviruses formed plaques on Δ*wzm* and Δ*wbpH*. Norfolk formed no detectable plaques on Δ*galU*, Δ*ssg*, or Δ*wzy*, whereas Arkell formed plaques on Δ*galU* but not on Δ*ssg* or Δ*wzy*. Plaque assays are representative of two independent experiments. **B.** Adsorption of Arkell to WT PAO1 and Δ*galU*, Δ*ssg*, and Δ*wzy* strains carrying empty vector or the corresponding complement. Adsorption was calculated relative to a cell-free phage control. Complementation restored adsorption toward WT levels in all three mutant backgrounds. Bars represent means, error bars indicate ± SD, and individual replicate values are shown. Results are from two independent experiments.

Both Norfolk and Arkell formed plaques on Δ*wzm* and Δ*wbpH* at levels comparable to those on WT PAO1, indicating that neither CPA nor OSA was required for infection under the conditions tested (**Figure 4A**). However, their responses differed on the core-associated mutants. Norfolk did not plaque on Δ*galU*, Δ*ssg*, or Δ*wzy*. In contrast, Arkell retained the ability to infect Δ*galU*, although plaque formation was approximately 10-fold lower than on WT PAO1; like Norfolk, it failed to plaque on Δ*ssg* and Δ*wzy* (**Figure 4A**). We next tested three additional Pbunaviruses, Binkley, Whitton, and Kipling (5), to determine whether the inability to form plaques on Δ*ssg* was shared among other members of the genus. All three also failed to form plaques on Δ*ssg* (**Supplementary Figure S4**).

To assess whether adsorption could explain Arkell’s distinct plaquing phenotypes, we measured adsorption to WT PAO1 and the Δ*galU*, Δ*ssg*, and Δ*wzy* mutants carrying an EV or the corresponding complement. Adsorption was calculated relative to a cell-free phage control. Mean adsorption was approximately 94% for WT PAO1 + EV, compared with 32%, 16%, and 12% for Δ*galU* + EV, Δ*ssg* + EV, and Δ*wzy* + EV, respectively (**Figure 4B**). Complementation restored adsorption to approximately WT levels in all three mutant backgrounds. However, variability between biological replicates and the limited number of replicates precluded firm comparisons among mutants. Although mean adsorption was higher to Δ*galU* than to Δ*ssg* or Δ*wzy*, it was not clear whether these differences account for Arkell’s ability to form plaques on Δ*galU* but not on the other two mutants.

### Pbunavirus tail fibres contain three tandem repeat modules

Given the differences in host susceptibility between Norfolk and Arkell, we compared their predicted tail-fibre proteins with those of Binkley, Whitton, and 36 homologues from sequenced Pbunavirus genomes to assess sequence variation. Of the 40 proteins analyzed, 37 were 957–964 amino acids long, whereas the Arkell, Epa13, and R12 proteins were approximately 120 amino acids shorter (**Supplementary File F2**).

To examine the predicted structural organization of the tail fibre, we generated an AlphaFold3 (36) model of the Norfolk protein (gp47) (**Figure 5A**). Given that the homologous protein gp46 from phage E217 has been modelled as a trimer (19), we also modelled the Norfolk protein as a homotrimer (**Figure 5B**). However, the predicted assembly had a low interface predicted template modeling (ipTM) score of 0.41, indicating limited confidence in the interchain arrangement. We therefore used the model to examine putative domain organization rather than to infer the detailed structure of the assembled tail fibre. The model contained three structurally similar subdomains arranged in tandem along the distal half of the protein. Two independent repeat-detection methods also identified three related sequence modules, designated M1, M2, and M3 (**Figure 5B**).

**Figure 5.**
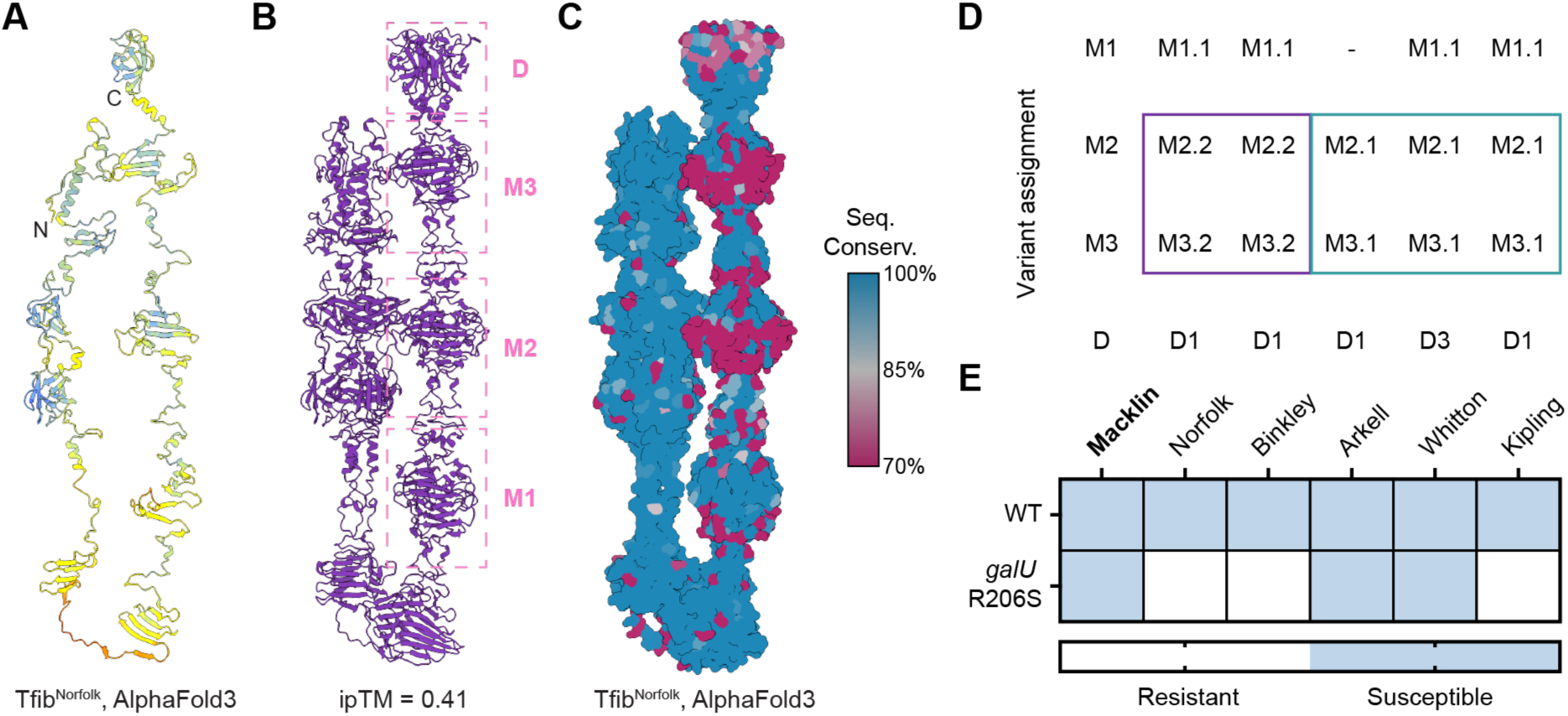
Pbunavirus tail fibres contain three tandem repeat modules with variable sequence conservation. **A.** AlphaFold3-predicted (36) monomeric structure of the Norfolk tail-fibre protein (gp47), coloured by per-residue predicted local distance difference test (pLDDT; blue = 100, light blue = 90, yellow = 70, orange = 50, red = 0). **B.** AlphaFold3-predicted (36) homotrimeric model of the Norfolk tail fibre shown in cartoon representation. The three tandem repeat modules (M1–M3) and distal region (D) are outlined by pink dashed boxes. The ipTM score is 0.41, indicating low confidence in the predicted interchain arrangement. The PAE plot for the homotrimer, visualized using UCSF ChimeraX (59), is shown in **Supplementary Figure S9A**. **C.** Surface representation of the predicted tail-fibre trimer coloured by per-position amino acid conservation across 37 full-length Pbunavirus tail-fibre homologues, ranging from 70% (magenta) to 100% (blue). **D.** Sequence-class assignments for modules M1–M3 and the distal region (D) in the indicated Pbunavirus tail fibres, with the corresponding phages listed below. Purple and teal boxes highlight shared M2 and M3 sequence classes in Norfolk and Binkley and in Arkell, Whitton, and Kipling, respectively. A dash indicates the absence of M1 in Arkell. **E.** Plaque formation by the indicated phages on the spontaneous Norfolk-resistant *galU* R206S mutant. Macklin was included as a positive control for infection. Plaque assays used to generate the heat map are shown in **Supplementary Figure S7**.

Pairwise sequence identity among the three modules within Norfolk ranged from 28.0% to 36.1%, indicating they were distinct from one another (**Supplementary Table S2; Supplementary File F2**). Across the 37 full-length homologues, mean pairwise identity was 91.5% for M1, 76.0% for M2, and 78.2% for M3, compared with 97.6% in the N-terminal region and 85.8% in the distal region beyond M3 (**Figure 5C**). Alignment of the three shorter proteins to longer homologues showed that Arkell and Epa13 lacked M1, whereas R12 lacked M2; each deletion spanned approximately one module (121–123 amino acids) (**Supplementary Figure S5**).

Sequence comparisons further identified one sequence class for M1, two each for M2 and M3, and three for the distal region (**Supplementary Figure S6; Supplementary File F2**).

Norfolk and Binkley shared the same classes across all four regions (M1–M3, D). Arkell and Whitton shared alternative M2 and M3 classes but differed elsewhere: Arkell lacked M1, whereas Whitton retained M1 and a less common distal class (**Figure 5D**).

We next tested whether these sequence patterns were associated with the ability to form plaques on the spontaneous Norfolk-resistant isolate carrying a *galU* mutation. Arkell and Whitton formed plaques on this isolate, whereas Norfolk and Binkley did not (**Figure 5E; Supplementary Figure S7**). The shared M2 and M3 classes in Arkell and Whitton initially suggested a possible association with infection of the *galU* R206S isolate. However, Kipling also shared these classes but failed to form plaques on the isolate. Thus, M2 and M3 sequence classes alone did not explain the observed differences in host range.

### An Arkell tail-fibre P466S variant is associated with altered plaque morphology and Δ*galU* host range

During propagation of Arkell on Δ*galU*, turbid plaques were observed alongside occasional clear plaques. Following three rounds of plaque purification, the clear-plaque lineage consistently formed clear plaques on Δ*galU* but did not form detectable plaques on WT PAO1 (**Figure 6A**). The turbid-plaque lineage predominantly formed turbid plaques on Δ*galU*, although occasional clear plaques were also observed, and it retained the ability to form plaques on both hosts.

**Figure 6.**
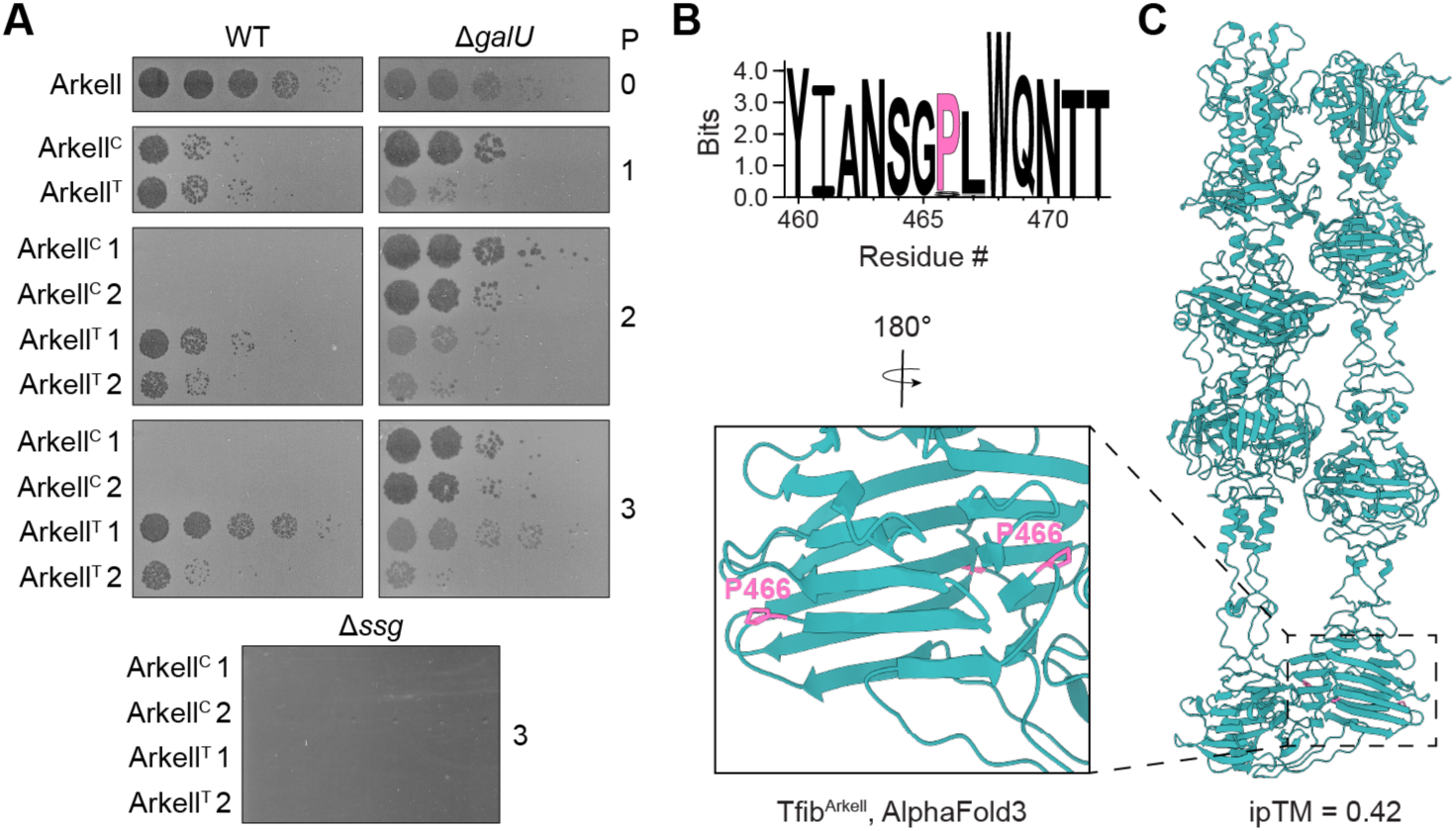
An Arkell tail-fibre variant is associated with altered plaque morphology and host range. **A.** Plaque assays of clear-plaque (Arkell^C^) and turbid-plaque (Arkell^T^) lineages following three rounds of passage (P1–P3) on WT PAO1 and Δ*galU*. The final passage (P3) was also tested on Δ*ssg*. Passage numbers are indicated to the right of the panel. Arkell^C^ formed plaques on Δ*galU* but not WT PAO1, whereas Arkell^T^ formed plaques on both hosts. Neither lineage formed detectable plaques on Δ*ssg*. Results are representative of two independent experiments. **B.** Amino acid sequence logo showing conservation of the region surrounding residue 466 among 40 homologous Pbunavirus tail-fibre proteins. Proline (P), highlighted in pink, is present at this position in 38 of the 40 proteins. Residue numbering corresponds to the Arkell tail-fibre protein (gp48). **C.** AlphaFold3-predicted (36) homotrimeric model of the Arkell tail fibre (gp48) shown in cartoon representation (ipTM=0.42). A rotated view (180° about the Y-axis) and an inset show the predicted position of P466, highlighted in pink. The model predicts P466 to be solvent-exposed; however, the predicted location should be interpreted cautiously given the limited confidence in the trimeric arrangement. The AlphaFold3 (36) model coloured by pLDDT and the PAE plot, visualized using UCSF ChimeraX (59), are shown in **Supplementary Figure S9**.

To identify genetic differences associated with these phenotypes, we sequenced two isolates from each lineage and compared them with the Arkell reference genome. Both clear-plaque isolates carried a P466S substitution in the predicted tail-fibre protein, whereas both turbid-plaque isolates retained proline at this position. P466 lies within the conserved N-terminal region, where 38 of the 40 homologous tail-fibre proteins examined contained proline at the corresponding position, while two contained serine (**Figure 6B**). These two proteins were from SN, the closest sequenced relative of Binkley, and KPP12, a close relative of Arkell with 98.7% sequence identity across the N-terminal region.

We mapped P466 onto an AlphaFold3 (36) model of the Arkell tail-fibre homotrimer to illustrate its predicted location (**Figure 6C**). Although P466 was predicted to be solvent-exposed, the low confidence in the predicted assembly (ipTM=0.42) and the absence of resolved structural information for the corresponding region of the homologous Pbunavirus E217 protein gp46 (19) precluded reliable inference of the substitution’s structural consequences.

Although P466S was identified in two independent clear-plaque isolates, reverse-genetic analysis is required to establish whether this substitution causes the observed phenotypes.

Neither the clear- nor turbid-plaque lineage formed detectable plaques on Δ*ssg* (**Figure 6A**), consistent with the inability of other LPS-targeting phages tested to infect this mutant. Thus, the differential susceptibility of Δ*galU* and Δ*ssg* reinforces that distinct LPS biosynthesis defects can have different effects on phage susceptibility.

## DISCUSSION

LPS is a receptor for many phages (1, 3), yet how its structural variation influences phage susceptibility remains poorly understood. Here, we identify *ssg*, encoding a putative glycosyltransferase (14), as an important determinant of susceptibility to the Pbunaviruses tested and show that the extent of LPS truncation does not reliably predict resistance. We also characterize three tandem repeat modules in Pbunavirus tail fibres and identify a tail-fibre variant associated with altered plaque morphology and host compatibility. Together, these findings highlight how variation in both LPS architecture and phage receptor-binding proteins can shape phage susceptibility.

Independent resistance selections using different phages identified various mutations in *ssg*, and complementation restored susceptibility to the selecting Pbunaviruses (**Figure 2B,C**). In the Binkley-resistant isolate, expression of WT *ssg* restored susceptibility despite a second mutation in *waaF*, supporting a role for *ssg*, although a contribution from *waaF* cannot be excluded. These findings extend previous reports linking *ssg* disruption to resistance against phages from multiple genera (10, 12, 25, 26, 42). To our knowledge, A217E is the first reported missense *ssg* allele associated with phage resistance. Its proximity to a predicted ligand-contacting residue and the high conservation of A217 make it a candidate for functional investigation, although the biochemical activity of Ssg and the functional consequences of A217E remain to be characterized.

Comparisons among mutants with distinct LPS defects suggest that phage susceptibility depends on the specific structural consequences of LPS remodelling rather than simply the extent of truncation. Although Δ*ssg* and Δ*galU* showed similar antibody-recognition profiles, their LPS species differed in electrophoretic mobility, consistent with structural differences not resolved by serological profiling (**Figure 3C**). These mutants also showed distinct infection phenotypes: phage Arkell infected Δ*galU* but not Δ*ssg*, despite Δ*ssg* being predicted to retain more of the LPS core (**Figure 3B**; **Figure 4A**) (14, 27, 28). Pbunaviruses Binkley, Whitton, and Kipling also failed to form detectable plaques on Δ*ssg* (**Supplementary Figure S4**). Similarly, Δ*wzy*, which retains a single OSA unit in its core-plus-one glycoform (41), resisted both Arkell and Norfolk infection. Thus, Arkell infected the more extensively truncated Δ*galU* mutant but not Δ*ssg* or Δ*wzy*, which retain more complete LPS structures. A comparable pattern has been reported for Litunavirus DEV, which infects some deeply truncated LPS mutants but not Δ*wzy* (43). Loss of either OSA or CPA alone did not prevent Norfolk or Arkell infection, contrasting with previous proposals that Pbunaviruses require OSA-associated structures (19).

Two models could explain how Ssg disruption alters LPS assembly and phage susceptibility. Ssg may affect formation of the Glc^I^ branch required for WapR-dependent addition of L-rhamnose, which has been proposed to mediate Pbunavirus recognition based on the resistance of a Δ*wapR* mutant (**Figure 3B; model I**) (15, 20). Alternatively, Ssg may catalyze addition of Glc^III^, as inferred from its genomic context and the absence of an identified glycosyltransferase responsible for this step (**Figure 3B; model IIa,b**) (12, 14, 28). Notably, the truncated capped core of the Δ*wapR* mutant lacks both Glc^I^ and Glc^III^ (15), suggesting that its resistance phenotype may reflect broader structural changes that overlap with those in Δ*ssg*, rather than loss of L-rhamnose alone. Neither model has been biochemically validated, and neither readily explains why Δ*wapR* retains weak 5c-101 reactivity (15), whereas Δ*ssg* shows none (**Figure 3C**). Because 5c-101 recognizes Glc^IV^ on the uncapped core (38), this difference may reflect changes in the abundance, structure, or presentation of the Glc^IV^-containing uncapped-core glycoform following Ssg disruption.

Arkell infection of Δ*galU*, which lacks UDP-glucose-derived outer-core sugars (27), challenges the model in which an intact Glc^I^–L-rhamnose-containing branch is essential for infection (**Figure 3B**; **Figure 4A**). This suggests that Arkell susceptibility does not require these glucose-derived sugars, although the organization or presentation of the remaining LPS may influence infection. The inability of Arkell to infect Δ*ssg* and Δ*wzy*, despite their different LPS structures, further suggests that the overall organization of LPS, rather than the presence of individual sugars alone, may influence productive infection.

The adsorption measurements did not readily explain the differences in Arkell infection across the LPS mutants. Although mean adsorption was low across Δ*galU*, Δ*ssg*, and Δ*wzy*, Arkell formed plaques only on Δ*galU* (**Figure 4B**). Similarly, previous work showed that phage DEV adsorption to a *galU lptD* double mutant was comparable to that of the *galU* single mutant, although the double mutant was resistant (44). These findings suggest that adsorption levels alone do not predict productive infection. Direct characterization of LPS structure, coupled with assays measuring phage DNA delivery and replication, will be needed to determine how *ssg*-mediated surface remodelling restricts Arkell infection.

Ssg may also influence surface properties beyond the LPS core. In *Pseudomonas alkylphenolia*, *ssg* disruption alters both LPS and exopolysaccharide biosynthesis (28), and *ssg* is required for infection by Clew-1, which uses the exopolysaccharide Psl rather than LPS as its receptor (42). Thus, resistance in Δ*ssg* may reflect alterations to the LPS core, additional Ssg-dependent changes in surface polysaccharide composition or organization, or both.

Variation in phage receptor-binding proteins may further explain host-range differences that receptor genotype alone cannot predict. Our analyses support a modular Pbunavirus tail-fibre architecture comprising a conserved N-terminal region, three related but variable repeat modules (M1–M3), and a variable distal domain (**Figure 5B,C**), extending previous analyses of Pbunavirus tail-fibre diversity (20, 45, 46). Although 37 of 40 homologues retained three modules, Arkell and Epa13 lack M1, while R12 lacks M2, indicating that fewer than three modules can support productive infection. Module class did not consistently predict host range. For example, Arkell and Whitton shared M2 and M3 classes and infected the *galU* R206S isolate that was resistant to Norfolk, whereas Kipling shared those classes but could not infect this host (**Figure 5D,E**). Previous studies have demonstrated that tail-fibre variation can alter host range. Introduction of the Pa12 tail fibre into phage 14-1 enabled infection of PA14, while swapping a Pa12 tail-fibre region into F8 expanded its host range (20). However, the contributions of individual modules and domains to host-range variation remain unresolved. Sequence divergence across M1–M3 and the distal region may contribute to the differences observed here, which could be investigated using domain-specific chimeras.

The Arkell P466S variant provides a candidate link between tail-fibre variation and host compatibility. Both independently sequenced clear-plaque isolates carried P466S, whereas turbid-plaque isolates retained the ancestral proline. The parental lineage formed clear plaques on WT PAO1 but turbid plaques on Δ*galU*, whereas the P466S lineage formed clear plaques on Δ*galU* but failed to form detectable plaques on WT PAO1 (**Figure 6A**). This pattern suggests that P466S is associated with a shift in host compatibility toward Δ*galU*, potentially through altered receptor accessibility or presentation rather than recognition of a new receptor. Whether the residual turbidity reflects slower infection spread or cell-to-cell heterogeneity remains unresolved.

P466 lies within the highly conserved N-terminal region, where proline is present in 38 of 40 tail-fibre homologues. This region corresponds to a proposed lectin domain in the related Pbunavirus E217, hypothesized to bind OSA, although its role in receptor recognition remains unvalidated (19). Structural predictions provide limited insight into the consequences of P466S given the low confidence in the predicted tail-fibre assembly (**Figure 6C**). Neither Arkell lineage infected Δ*ssg*, indicating that the altered host compatibility associated with P466S did not overcome the infection barrier imposed by this LPS background (**Figure 6A**). Other Pbunavirus studies have linked tail-fibre substitutions to altered host range, including variants capable of infecting *wzy* mutants (24, 47). Unlike these reported distal mutations, P466S lies near the proximal boundary of the repeat-module array, raising the possibility that substitutions at different positions influence host compatibility through distinct structural contexts. Reverse-genetic validation is needed to establish whether P466S causes the observed plaque phenotypes, while receptor-binding assays could clarify how this substitution influences host compatibility across different LPS backgrounds.

Overall, our findings highlight the interplay of bacterial surface architecture and phage receptor-binding protein diversity in determining phage susceptibility. Phages can serve as probes of bacterial surface biology, revealing how changes in receptor architecture influence infection (48, 49). Defining the structural and physiological consequences of LPS remodelling will be essential to understanding these interactions. The relative conservation of the LPS core, together with evidence that some resistance-associated mutations reduce bacterial fitness or restore antibiotic sensitivity, supports further exploration of LPS biosynthesis as a target for phage steering (20, 25, 43, 50). More broadly, experimentally validated links between bacterial genotype, phage receptor-binding proteins, and host susceptibility could improve machine-learning-based host-range prediction (51–53) and inform the design of phage cocktails with complementary host ranges while helping anticipate cross-resistance (3).

## MATERIALS AND METHODS

### Bacterial strains, plasmids, and phages

Bacterial strains, plasmids, and phages are listed in **Supplementary Table S3**. *Escherichia coli* and *P. aeruginosa* were grown in lysogeny broth (LB; BioShop) at 37°C with shaking at 200 rpm or on 1.5% LB agar supplemented with gentamicin as required. Gentamicin was used at 15 µg/mL for *E. coli* and 30 µg/mL for *P. aeruginosa*.

Plasmids were introduced into *E. coli* by heat shock and into *P. aeruginosa* by electroporation. Constructs were verified by whole-plasmid sequencing (Plasmidsaurus and Flow Genomics).

### Phage isolation and genome sequence analysis

Phage isolation, genome assembly, and annotation were performed as described previously (54), using *P. aeruginosa* PAO1 Δ*pilA* Δ*wbpH* Δ*wzm* (Δ*pilA* ΔO-antigen) as the enrichment host. Six phages were isolated: Ward, Macklin (29), Norfolk, Binkley, Arkell, and Whitton.

Genus- and species-level classifications were assigned using taxMyPhage (v0.1.6) (30), which infers taxonomy based on intergenomic nucleotide similarity to ICTV-classified reference genomes. ANI values reported here are those returned by taxMyPhage, and a 95% ANI threshold was used for species-level assignment (31).

### Phage propagation and titration

All phages were propagated on *P. aeruginosa* PAO1. Overnight cultures were subcultured 1:100 into LB and grown to an optical density at 600 nm (OD_600_) of 0.3–0.5. Cultures were infected at a multiplicity of infection (MOI) of 0.1 and incubated at 37°C with shaking at 200 rpm until complete lysis. Lysates were clarified by centrifugation at 21,000 × g for 10 min and filtered through sterile 0.45-µm filters. Phage titres were determined by plaque assay following serial dilution in phage buffer (68 mM NaCl, 10 mM Tris-HCl [pH 7.5], 10 mM CaCl_2_, and 10 mM MgSO_4_) and expressed as plaque-forming units per millilitre (PFU/mL).

### Phage plaquing assays

Bacteria were grown overnight in LB at 37°C with shaking at 200 rpm, supplemented with gentamicin when required, and subcultured 1:100 into fresh LB. Cultures were incubated for 3–4 h at 37°C with shaking at 200 rpm and standardized to an OD_600_ of 0.3. A 120-µL volume of culture was mixed with 12 mL of molten LB top agar (0.6% agar) and overlaid onto 1.5% LB agar in rectangular Nunc OmniTray single-well plates or standard Petri dishes. Gentamicin was included in the agar when required to maintain plasmids. After solidification, plates were air-dried in a biosafety cabinet for 40 min.

Phage stocks were standardized to 10^8^ PFU/mL and serially diluted 10-fold in phage buffer. Five microlitres of each dilution was spotted onto the prepared plates. After air-drying for 20 min, plates were incubated at 37°C for 18 h and imaged. Phage titres were estimated from the highest dilution yielding countable plaques. When no plaques were detected at any dilution, infectivity was considered below the assay’s limit of detection.

### Isolation and sequencing of phage-resistant mutants

*P. aeruginosa* PAO1 Δ*pilA* ΔO-antigen was subcultured 1:100 from an overnight culture into 5 mL of LB and grown at 37°C with shaking at 200 rpm to an OD_600_ of 0.6. Phage and bacterial cultures were mixed at an MOI of 10 by combining 12 µL of phage stock (10^10^ PFU/mL) with 40 µL of bacterial culture, assuming an OD_600_ of 0.6 corresponded to approximately 3 × 10^8^ colony forming units/mL. The mixture was added to 12 mL of molten LB top agar (0.6% agar) and poured onto Petri dishes. Plates were incubated overnight at 37°C or until phage-resistant colonies appeared. Four putative resistant colonies were picked and streaked for single colonies on 1.5% LB agar, followed by overnight incubation at 37°C.

Phage resistance was confirmed by streaking assays. Phage stocks (5 µL, 10^8^–10^10^ PFU/mL) were spotted at four evenly spaced positions on 1.5% LB agar plates. Single colonies derived from putative resistant isolates were streaked across the phage spots. Plates were air-dried on the bench for 20 min and incubated overnight at 37°C. Isolates that grew beyond the phage spots were retained as phage-resistant mutants. One confirmed resistant isolate per phage was selected for genomic DNA extraction using the Wizard Genomic DNA Purification Kit.

Illumina sequencing was performed at SeqCenter (Pittsburgh, PA, USA), and reads were compared with those of the parental Δ*pilA* ΔO-antigen enrichment strain using breseq (v0.39.0) (33) to identify mutations. Mutations related to LPS and flagellar biosynthesis were reported in Figure 2B and Supplementary Table S1.

### Mutant strain complementation

Previously published mutant strains were obtained from the laboratory strain collection; their genotypes and original references are listed in **Supplementary Table S3**. Primers listed in **Supplementary Table S4** were used to amplify the *galU*, *ssg*, and *wzy* coding sequences from *P. aeruginosa* PAO1 genomic DNA. The resulting fragments were cloned into the arabinose-inducible vectors pHERD30T (*galU* and *ssg*) or pBADGr (*wzy*) using EcoRI and HindIII restriction digestion followed by ligation. Constructs were transformed into *E. coli* DH5α for propagation and subsequently introduced by electroporation into the corresponding phage-resistant isolates or clean deletion mutants. For phage-resistant isolates carrying mutations in *galU* or *ssg*, the corresponding WT gene was supplied in trans. Gentamicin was used to maintain plasmids in all plaquing and adsorption assays. L-arabinose was not added at any stage; complemented and EV strains therefore relied on basal, uninduced expression from the araC–pBAD promoter, which was sufficient to restore phage susceptibility and adsorption.

### Sequence conservation analysis of GalU and Ssg

Homologues of *P. aeruginosa* PAO1 GalU (UniProt Q9I291; 279 amino acids) and Ssg (UniProt Q9HUG4; 318 amino acids) were identified using jackhmmer (HMMER v3.4) (55) against the UniProt Reference Proteomes database (release 2025_01), restricted to Bacteria. Searches were performed through the EMBL-EBI HMMER web server (accessed October 2026) (56) for one iteration. For each sequence, domain-level results were consolidated by retaining the highest domain bit score and combining the reference positions covered by all aligned domains. Sequence coverage was calculated as the fraction of the reference protein covered by the combined alignment.

Hits were filtered to retain sequences with at least 80% reference coverage, lengths no greater than 1.25 times the reference protein length, valid genus and species annotations, and one sequence per species (highest bit score). GalU homologues were further restricted to entries annotated as UTP–glucose-1-phosphate uridylyltransferase and not annotated as fragments, yielding 4,764 sequences. Because Ssg lacked informative functional annotations, a bit-score threshold of 150 was applied after coverage filtering. This threshold fell within the largest gap in the score distribution (66.5–182.2 bits) and yielded 35 sequences. Sequence counts at each filtering stage are provided in **Supplementary File F1**.

Conservation at GalU residue R206 and Ssg residue A217 was assessed using the corresponding columns in the jackhmmer alignments. Residue assignments were independently checked by global pairwise alignment to the reference sequences using Biopython (v1.86) PairwiseAligner (57), with the BLOSUM62 substitution matrix, a gap-opening penalty of −11, and a gap-extension penalty of −1. Assignments were concordant between the jackhmmer and pairwise alignments for 4,762 of 4,764 GalU homologues and all 35 Ssg homologues. Sequence logos were generated using the WebLogo server (v3.9.0) (58) centred on each mutation site (±10 residues) to visualize local sequence conservation (**Supplementary Figure S3**).

### Structural modeling and analysis

The structure of *P. aeruginosa* PAO1 GalU in complex with UDP-glucose (PDB 8F73) (35) was retrieved from the Protein Data Bank; chain A and its bound UDP-glucose were used for all analyses.

Structural models were generated using AlphaFold3 (36) via the AlphaFold Server. The following were predicted: Ssg (UniProt accession Q9HUG4) was modelled in a 1:1 complex with UDP-glucose (PDB chemical component ID UPG). The Norfolk tail-fibre protein gp47 and the Arkell tail-fibre protein gp48 were each modelled as both monomers and homotrimers.

Model confidence was assessed using predicted local distance difference test (pLDDT) scores, predicted aligned error (PAE) plots, and ipTM scores, where applicable.

Structures were visualized and analyzed using UCSF ChimeraX (v1.7.1) (59) to assess ligand proximity and predicted solvent accessibility of selected residues.

### Whole-cell lysate preparation and LPS immunoblotting

Bacterial cells were streaked onto 1.5% LB agar and incubated overnight. Cells were collected using an inoculating loop and resuspended in 5 mL of sterile 1× phosphate-buffered saline (PBS; pH 7.4). The suspension was standardized to an OD_600_ of 1.0, and 2 mL was centrifuged at 21,000 × g for 2 min. The pellet was resuspended in 75 µL of 1× PBS, vortexed at high speed for 10 s, boiled for 10 min, and cooled to room temperature. Proteinase K (2 µL; 20 mg/mL) was added, and samples were incubated at 55°C for 1.5 h. Samples were mixed with 75 µL of 2× sodium dodecyl sulfate–polyacrylamide gel electrophoresis (SDS-PAGE) sample loading buffer (125 mM Tris-HCl, pH 6.8; 2% β-mercaptoethanol; 20% glycerol; 4% SDS; 0.001% bromophenol blue), boiled for 10 min, and centrifuged at 21,000 × g for 5 min. Samples were used immediately or stored at −20°C.

Samples were separated on 4–20% Mini-PROTEAN TGX precast gels (Bio-Rad) alongside a BLUelf prestained protein ladder (FroggaBio) at 120 V in 1× Tris-glycine running buffer. Gels were cooled with ice packs until the dye front reached the bottom. LPS was transferred to a 0.45-µm nitrocellulose membrane (Bio-Rad) for 1 h at 225 mA in 1× transfer buffer containing 20% methanol and Tris-glycine buffer prepared without SDS. Transfer was performed with stirring and cooling using an ice pack.

Membranes were blocked for 2 h at room temperature in 5% skim milk (Bio-Rad) prepared in 1× PBS and incubated overnight at room temperature with mouse monoclonal antibodies diluted 1:100 in 1× PBS: 5c-7-4, which recognizes a proximal-core epitope centred on D-galactosamine; 5c-101, which recognizes the terminal glucose residue Glc^IV^ in the LPS outer core; and 18-19, which recognizes the core-plus-one O-repeat glycoform (37, 38). The antibodies were obtained from hybridoma culture supernatants provided by Dr. Joseph S. Lam (University of Guelph). Membranes were washed with 1× PBS and incubated for 1 h at room temperature with alkaline phosphatase-conjugated goat anti-mouse secondary antibody (Bio-Rad) diluted 1:3,000 in 1× PBS. After washing, blots were developed using 5-bromo-4-chloro-3-indolyl phosphate (BCIP; BioShop) and nitro blue tetrazolium (NBT; BioShop) in alkaline phosphatase buffer (100 mM Tris, 100 mM NaCl, 5 mM MgCl_2_, pH 9.5).

### Phage adsorption assays

Overnight cultures of *P. aeruginosa* were subcultured 1:100 into 5 mL of LB supplemented with gentamicin and grown to an OD_600_ of 0.6. Arkell was diluted in phage buffer to 1.5 × 10^4^ PFU/mL. Bacterial culture (900 µL) was mixed with 100 µL of phage dilution. A bacteria-free control containing 900 µL of LB supplemented with gentamicin and 100 µL of phage dilution was prepared in parallel. Samples were mixed by inversion and incubated at 37°C with shaking at 200 rpm for 10 min. Samples were centrifuged at 17,000 × g for 2 min at 4°C to pellet the bacteria. A 100-µL volume of each supernatant was mixed with 120 µL of WT PAO1 culture and 12 mL of molten LB top agar (0.6% agar) supplemented with gentamicin, then poured onto standard Petri dishes. Plates were incubated overnight at 37°C, and plaques were counted to determine the titre of unadsorbed phage.

Adsorption efficiency was calculated as follows: Adsorption efficiency (%) = [1 − (P_sample_ / P_control_)] × 100, where P_sample_ is the free phage titre after incubation with bacteria and P_control_ is the free phage titre after the same incubation period without bacteria.

### Tail-fibre repeat and sequence diversity analysis

The predicted tail-fibre protein of phage Arkell (841 amino acids; gp48) was used as a BLASTP query against a local RefSeq viral protein database (downloaded February 2026; 710,550 sequences), using BLAST+ (v2.17.0), an E-value threshold of 1 × 10^-5^, and -max_target_seqs 10000. The search returned 90 hits representing 53 unique subject accessions. Query coverage was obtained from the BLASTP output, and GenBank records were used to assign taxonomy. Of the 53 unique subjects, 37 were classified as Pbunavirus. Sequences outside 0.75–1.25 times the query length (631–1,051 amino acids) were excluded, leaving 36 homologues. Tail-fibre proteins from Norfolk (gp47), Binkley (gp49), Arkell (gp48), and Whitton (gp50), obtained from genomes sequenced in this study, were added to generate the 40-sequence dataset. Kipling, isolated previously (5), was included in regional comparisons, giving 41 sequences for regional analyses.

Tandem repeats in the Norfolk tail-fibre protein were identified using RADAR (60) (accessed October 2026). RADAR detected four repeat copies, including one partial repeat, spanning residues 460–873. The three full-length repeats were designated M1 (residues 524– 647), M2 (648–769), and M3 (770–873). HHrepID (61) (accessed October 2026) independently supported three repeat copies, with probabilities of 100.00, 100.00, and 99.77, respectively. The N-terminal region (residues 1–523) and distal region (residues 874–962) were defined relative to the repeat array using Norfolk protein numbering.

Tail-fibre sequences were aligned using MAFFT (v7.526) (62) with the G-INS-i strategy (--globalpair --maxiterate 1000 --anysymbol). Norfolk residue coordinates were mapped onto the alignment to extract the five regions from each protein. For the three shorter proteins, the repeat array was aligned against each full-length homologue after computational deletion of M1, M2, or M3 in turn. The highest-scoring configuration was used to identify the missing module, and deletion sizes were determined from the corresponding alignment gaps (**Supplementary Figure S5**). For these proteins, assigned repeat blocks were used to define M1–M3 rather than Norfolk coordinate windows. Region sequences and mapped boundaries are provided in **Supplementary File F2**.

Pairwise sequence identities were calculated using Biopython (v1.86) PairwiseAligner (57) in global mode with the BLOSUM62 substitution matrix, a gap-opening penalty of −11, and a gap-extension penalty of −1; terminal gaps were penalized. Identity was calculated as the number of identical positions divided by the total alignment length, including gaps. Within each region, every protein carrying that region was compared with every other, and the mean of these comparisons was reported. Identities among the three Norfolk repeat modules were calculated by the same method (**Supplementary Table S2**).

Identity distributions were examined separately for each region to identify gaps separating clusters of similar sequences. Where a gap was present, the clustering threshold was set at the midpoint of the widest empty interval: 66.4% for M2, 65.0% for M3, and 83.1% for the distal region. The N-terminal region and M1 lacked such a gap and were treated as single classes. Sequences were clustered using CD-HIT (v4.8.1) (63) with global identity (-G 1) at thresholds of 0.664 for M2, 0.650 for M3, and 0.831 for the distal region, using word sizes of 4, 4, and 5, respectively. Pairwise identity matrices were plotted as heat maps using GraphPad Prism (v10.5.0) (**Supplementary Figure S6**).

Per-residue conservation was calculated independently of pairwise identity as the percentage of the 37 full-length homologues carrying the Norfolk residue at each alignment position. These values were used for **Figure 5C** and to colour the AlphaFold3 (36) Norfolk trimer model in ChimeraX (v1.7.1) (59).

The residue corresponding to Arkell P466 was identified in the MAFFT alignment and recorded for each sequence in the 40-sequence dataset. Residue frequencies were tallied to assess conservation across homologues. A sequence logo centred on Arkell P466 (±6 residues) was generated using the WebLogo server (v3.9.0) (58).

### Plaque purification and sequencing of Arkell plaque-morphology variants

Arkell stocks (10^8^ PFU/mL) were serially diluted 10-fold in phage buffer and spotted onto soft-agar overlays containing WT PAO1 or PAO1 Δ*galU*, as described under *Phage plaquing assays*. Plates were incubated overnight at 37°C. Two clear plaques and two turbid plaques were selected from the Δ*galU* plates and each resuspended in 50 µL of phage buffer. Each isolate was passaged independently by serial dilution and spotting onto overlays containing WT PAO1 or PAO1 Δ*galU*. This procedure was repeated for three passages.

Following the third passage, each phage lineage was amplified independently in 2 mL cultures of PAO1 Δ*galU* grown to an OD_600_ of 0.6. Cultures were incubated overnight, and lysates were clarified by centrifugation and filtered as described under *Phage propagation and titration*. Phage genomic DNA was extracted using the Norgen Biotek Phage DNA Isolation Kit. Illumina sequencing was performed by SeqCenter (Pittsburgh, PA, USA). Sequencing reads were compared with the parental Arkell genome using breseq (v0.39.0) (33) to identify sequence variants.

### Data visualization and statistical analysis

Graphs were generated using GraphPad Prism (v10.5.0). Structural models were visualized using UCSF ChimeraX (v1.7.1) (59).

No statistical hypothesis testing was performed: the number of replicates was insufficient to support quantitative comparisons among strains, and differences in adsorption are therefore described qualitatively.

### Data availability

Sequence identifiers, filtering summaries, extracted region sequences, and pairwise identity matrices are provided in **Supplementary Files F1** and **F2**. Annotated phage genome sequences were deposited in GenBank under the following accession numbers: QB263994 (*Pseudomonas* phage Ward), QB263992 (*Pseudomonas* phage Macklin), QB263993 (*Pseudomonas* phage Norfolk), QB263991 (*Pseudomonas* phage Binkley), QB263990 (*Pseudomonas* phage Arkell), and QB263995 (*Pseudomonas* phage Whitton).

## Supporting information

Qaderi et al Supplementary Figures and Tables

Qaderi et al Supplementary File F1

Qaderi et al Supplementary File F2

## ACKNOWLEDGEMENTS AND FUNDING SOURCES

We thank Dr. Alexander P. Hynes for access to the Hynes Lab Bioinformatics Workstation, and Dr. Rabia Fatima, Dr. Steven D. Kelly, and members of the Burrows Lab for helpful discussions. This work was funded by a Canadian Institutes of Health Research Project grant (PJT-156080) to LLB. LLB held a Tier 1 Canada Research Chair in Microbe-Surface Interactions (CRC 2021-00103). IQ holds a doctoral Natural Sciences and Engineering Research Council of Canada Graduate Scholarship.

## REFERENCES

1. J. Bertozzi Silva, Z. Storms, D. Sauvageau, Host receptors for bacteriophage adsorption. FEMS Microbiol. Lett. 363, fnw002 (2016).

2. S. J. Labrie, J. E. Samson, S. Moineau, Bacteriophage resistance mechanisms. Nat. Rev. Microbiol. 8, 317–327 (2010).

3. V. N. Tran, L. L. Burrows, Steering the course: targeting and exploiting surface receptors in phage therapy. J. Bacteriol. 208, e00375–25 (2025).

4. J. S. Lam, V. L. Taylor, S. T. Islam, Y. Hao, D. Kocíncová, Genetic and functional diversity of *Pseudomonas aeruginosa* lipopolysaccharide. Front. Microbiol. 2 (2011).

5. I. Qaderi, et al., Structural diversification of phage tail fibers enables recognition of diverse type IV pili. Proc. Natl. Acad. Sci. 123, e2626959123 (2026).

6. J. V. Kus, E. Tullis, D. G. Cvitkovitch, L. L. Burrows, Significant differences in type IV pilin allele distribution among *Pseudomonas aeruginosa* isolates from cystic fibrosis (CF) versus non-CF patients. Microbiology 150, 1315–1326 (2004).

7. M. Rivera, T. R. Chivers, J. S. Lam, E. J. McGroarty, Common antigen lipopolysaccharide from *Pseudomonas aeruginosa* AK1401 as a receptor for bacteriophage A7. J. Bacteriol. 174, 2407–2411 (1992).

8. K. F. Jarrell, A. M. Kropinski, *Pseudomonas aeruginosa* bacteriophage phi PLS27-lipopolysaccharide interactions. J. Virol. 40, 411–420 (1981).

9. S. Yokota, T. Hayashi, H. Matsumoto, Identification of the lipopolysaccharide core region as the receptor site for a cytotoxin-converting phage, phi CTX, of *Pseudomonas aeruginosa*. J. Bacteriol. 176, 5262–5269 (1994).

10. J. Garbe, B. Bunk, M. Rohde, M. Schobert, Sequencing and Characterization of *Pseudomonas aeruginosa* phage JG004. BMC Microbiol. 11, 102 (2011).

11. Y. Yang, et al., Development of a bacteriophage cocktail to constrain the emergence of phage-resistant *Pseudomonas aeruginosa*. Front. Microbiol. 11, 327 (2020).

12. E. Maffei, et al., Phage Paride can kill dormant, antibiotic-tolerant cells of *Pseudomonas aeruginosa* by direct lytic replication. Nat. Commun. 15, 175 (2024).

13. E. J. Tong, et al., Lipopolysaccharide truncation and restoration drives a trade-off in resistance to two phages in Pseudomonas aeruginosa. [Preprint] (2026). Available at: https://www.biorxiv.org/content/10.64898/2026.01.20.700494v1 [Accessed 8 August 2026].

14. J. D. King, D. Kocíncová, E. L. Westman, J. S. Lam, Lipopolysaccharide biosynthesis in *Pseudomonas aeruginosa*. Innate Immun. 15, 261–312 (2009).

15. K. K. H. Poon, E. L. Westman, E. Vinogradov, S. Jin, J. S. Lam, Functional characterization of MigA and WapR: Putative rhamnosyltransferases involved in outer core oligosaccharide biosynthesis of *Pseudomonas aeruginosa*. J. Bacteriol. 190, 1857–1865 (2008).

16. K. F. Jarrell, A. M. Kropinski, Identification of the cell wall receptor for bacteriophage E79 in *Pseudomonas aeruginosa* strain PAO. J. Virol. 23, 461–466 (1977).

17. P.-J. Ceyssens, et al., Comparative analysis of the widespread and conserved PB1-like viruses infecting *Pseudomonas aeruginosa*. Environ. Microbiol. 11, 2874–2883 (2009).

18. K. Danis-Wlodarczyk, et al., Characterization of the newly isolated lytic bacteriophages KTN6 and KT28 and their efficacy against *Pseudomonas aeruginosa* biofilm. PLOS ONE 10, e0127603 (2015).

19. F. Li, et al., High-resolution cryo-EM structure of the *Pseudomonas* bacteriophage E217. Nat. Commun. 14, 4052 (2023).

20. W.-X. Yee, et al., Intracellular defenses and receptor masking both limit the success of a clinical *Pseudomonas aeruginosa* phage family. Cell Host Microbe (2026). 10.1016/j.chom.2026.10.011.

21. J. Fujiki, et al., Phage cocktails containing a dual-receptor Phikzvirus suppress resistance evolution in *Pseudomonas aeruginosa*. Appl. Environ. Microbiol. 92, e02095–25 (2026).

22. J. Garbe, et al., Characterization of JG024, a *Pseudomonas aeruginosa* PB1-like broad host range phage under simulated infection conditions. BMC Microbiol. 10, 301 (2010).

23. P. D. Abeyrathne, J. S. Lam, WaaL of *Pseudomonas aeruginosa* utilizes ATP in in vitro ligation of O antigen onto lipid A-core. Mol. Microbiol. 65, 1345–1359 (2007).

24. L. Meneses, et al., Directed evolution of phages in biofilms enhances *Pseudomonas aeruginosa* control through improved lipopolysaccharide recognition. Nat. Commun. 16, 10219 (2025).

25. S. Le, et al., Chromosomal DNA deletion confers phage resistance to *Pseudomonas aeruginosa*. Sci. Rep. 4, 4738 (2014).

26. X. Pan, et al., Genetic Evidence for O-Specific Antigen as Receptor of *Pseudomonas aeruginosa* Phage K8 and Its Genomic Analysis. Front. Microbiol. 7 (2016).

27. B. Choudhury, R. W. Carlson, J. B. Goldberg, The structure of the lipopolysaccharide from a *galU* mutant of *Pseudomonas aeruginosa* serogroup-O11. Carbohydr. Res. 340, 2761–2772 (2005).

28. Y. Veeranagouda, et al., Ssg, a putative glycosyltransferase, functions in lipo-and exopolysaccharide biosynthesis and cell surface-related properties in *Pseudomonas alkylphenolia*. FEMS Microbiol. Lett. 315, 38–45 (2011).

29. V. N. Tran, T. S. Lahane, I. Qaderi, H. Harvey, L. L. Burrows, Identification and characterization of new P. aeruginosa phages using a surface receptor platform. [Preprint] (2026). Available at: https://www.biorxiv.org/content/10.64898/2026.11.06.764861v1 [Accessed 8 November 2026].

30. A. Millard, et al., taxMyPhage: Automated Taxonomy of dsDNA Phage Genomes at the Genus and Species Level. PHAGE 6, 5–11 (2025).

31. D. Turner, A. M. Kropinski, E. M. Adriaenssens, A Roadmap for Genome-Based Phage Taxonomy. Viruses 13, 506 (2021).

32. B. Holloway, J. Egan, M. Monk, Lysogeny in *Pseudomonas aeruginosa*. Aust. J. Exp. Biol. Med. Sci. 38, 321–330 (1960).

33. D. E. Deatherage, J. E. Barrick, “Identification of Mutations in Laboratory-Evolved Microbes from Next-Generation Sequencing Data Using breseq” in Engineering and Analyzing Multicellular Systems: Methods and Protocols, Methods in Molecular Biology., L. Sun, W. Shou, Eds. (Springer, 2014), pp. 165–188.

34. S. P. B. van Beljouw, Y. Li, The biology of jumbo phages. Nat. Commun. 17, 5458 (2026).

35. L. Dirr, et al., Tetramerization is essential for the enzymatic function of the *Pseudomonas aeruginosa* virulence factor UDP-glucose pyrophosphorylase. mBio 15, e02114–23 (2024).

36. J. Abramson, et al., Accurate structure prediction of biomolecular interactions with AlphaFold 3. Nature 630, 493–500 (2024).

37. T. R. de Kievit, J. S. Lam, Monoclonal antibodies that distinguish inner core, outer core, and lipid A regions of *Pseudomonas aeruginosa* lipopolysaccharide. J. Bacteriol. 176, 7129–7139 (1994).

38. D. Kocíncová, Y. Hao, E. Vinogradov, J. S. Lam, Evidence that WapB Is a 1,2-glucosyltransferase of *Pseudomonas aeruginosa* involved in lipopolysaccharide outer core biosynthesis. J. Bacteriol. 193, 2708–2716 (2011).

39. H. L. Rocchetta, J. S. Lam, Identification and functional characterization of an ABC transport system involved in polysaccharide export of A-band lipopolysaccharide in *Pseudomonas aeruginosa*. J. Bacteriol. 179, 4713–4724 (1997).

40. L. L. Burrows, D. F. Charter, J. S. Lam, Molecular characterization of the *Pseudomonas aeruginosa* serotype O5 (PAO1) B-band lipopolysaccharide gene cluster. Mol. Microbiol. 22, 481–495 (1996).

41. T. R. de Kievit, T. Dasgupta, H. Schweizer, J. S. Lam, Molecular cloning and characterization of the rfc gene of *Pseudomonas aeruginosa* (serotype O5). Mol. Microbiol. 16, 565–574 (1995).

42. B. Walton, et al., A biofilm-tropic *Pseudomonas aeruginosa* bacteriophage uses the exopolysaccharide Psl as receptor. eLife 13, RP102352 (2025).

43. F. Forti, et al., Identification and impact on *Pseudomonas aeruginosa* virulence of mutations conferring resistance to a phage cocktail for phage therapy. Microbiol. Spectr. 11, e01477–23 (2023).

44. J. Nieto Noblecia, et al., *Pseudomonas aeruginosa* DEV phage exploits the essential LptD outer membrane protein as receptor for adsorption. mBio 17, e03561–25 (2026).

45. A. V. Chaplin, et al., *Pseudomonas* phage Banzai: Genomic and functional analysis of novel Pbunavirus with lytic activity against *Pseudomonas aeruginosa*. Viruses 17, 1088 (2025).

46. Z. Wu, et al., The C-terminus of the tail fiber protein of PB1-like phages is responsible for the host recognition. Virus Genes 61, 640–643 (2025).

47. J. Uchiyama, et al., Analyses of short-term antagonistic evolution of *Pseudomonas aeruginosa* strain PAO1 and Phage KPP22 (Myoviridae family, PB1-like virus genus). Appl. Environ. Microbiol. 82, 4482–4491 (2016).

48. R. E. Hancock, P. Reeves, Lipopolysaccharide-deficient, bacteriophage-resistant mutants of *Escherichia coli* K-12. J. Bacteriol. 127, 98–108 (1976).

49. K. F. Jarrell, A. M. Kropinski, Isolation and characterization of a bacteriophage specific for the lipopolysaccharide of rough derivatives of *Pseudomonas aeruginosa* strain PAO. J. Virol. 38, 529–538 (1981).

50. N. D. Menon, et al., Increased innate immune susceptibility in hyperpigmented bacteriophage-resistant mutants of *Pseudomonas aeruginosa*. Antimicrob. Agents Chemother. 66, e00239–22 (2022).

51. D. Boeckaerts, et al., Prediction of Klebsiella phage-host specificity at the strain level. Nat. Commun. 15, 4355 (2024).

52. A. J. C. Noonan, et al., Phylogeny-agnostic strain-level prediction of phage–host interactions from genomes using machine learning. Nat. Microbiol. 11, 2778–2793 (2026).

53. P. Y. Camejo, et al., A machine learning approach to predict strain-specific phage-host interactions. Sci. Rep. 15, 38249 (2025).

54. I. Qaderi, I. Chan, H. Harvey, L. L. Burrows, Structural conservation and functional role of TfpY-like proteins in type IV pilus assembly. J. Bacteriol. 207, e00343–24 (2025).

55. S. C. Potter, et al., HMMER web server: 2018 update. Nucleic Acids Res. 46, W200–W204 (2018).

56. F. Madeira, et al., The EMBL-EBI Job Dispatcher sequence analysis tools framework in 2024. Nucleic Acids Res. 52, W521–W525 (2024).

57. P. J. A. Cock, et al., Biopython: freely available Python tools for computational molecular biology and bioinformatics. Bioinformatics 25, 1422–1423 (2009).

58. G. E. Crooks, G. Hon, J.-M. Chandonia, S. E. Brenner, WebLogo: A Sequence Logo Generator. Genome Res. 14, 1188–1190 (2004).

59. E. C. Meng, et al., UCSF ChimeraX: Tools for structure building and analysis. Protein Sci. 32, e4792 (2023).

60. A. Heger, L. Holm, Rapid automatic detection and alignment of repeats in protein sequences. Proteins Struct. Funct. Bioinforma. 41, 224–237 (2000).

61. A. Biegert, J. Söding, De novo identification of highly diverged protein repeats by probabilistic consistency. Bioinformatics 24, 807–814 (2008).

62. K. Katoh, J. Rozewicki, K. D. Yamada, MAFFT online service: multiple sequence alignment, interactive sequence choice and visualization. Brief. Bioinform. 20, 1160–1166 (2019).

63. W. Li, A. Godzik, Cd-hit: a fast program for clustering and comparing large sets of protein or nucleotide sequences. Bioinformatics 22, 1658–1659 (2006).

