## Supplementary material for "*ssg*, encoding a putative glycosyltransferase, is a determinant of Pbunavirus susceptibility in *Pseudomonas aeruginosa*": Qaderi et al Supplementary Figures and Tables


**Running title:** Ssg and LPS-dependent Pbunavirus susceptibility


#For correspondence:
Dr. Lori L. Burrows
Email: lori.burrows@mcmaster.ca



**KEYWORDS:** *Pseudomonas aeruginosa*, bacteriophage, Pbunavirus, lipopolysaccharide, *ssg*, PA5001


Supplementary Figures S1–S9
Supplementary Tables S1–S4
Supplementary References

### SUPPLEMENTARY FIGURES

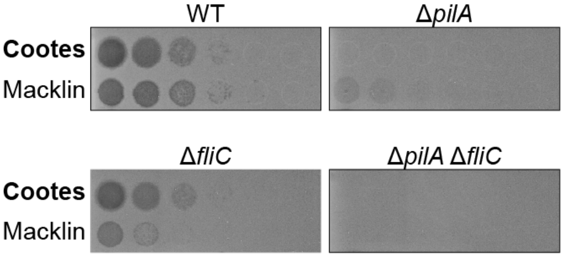


**Figure S1. Type IV pili and flagella contribute to efficient Macklin plaque formation.** Plaque assays showing infectivity of the Phikzvirus Macklin and the type IV pilus (T4P)-dependent phage Cootes on wild-type (WT) PAO1 and strains lacking the major pilin (Δ*pilA*), flagellin (Δ*fliC*), or both (Δ*pilA* Δ*fliC*). Macklin plaque formation was reduced on each single mutant and undetectable on the double mutant. Plaque assays are representative of two independent experiments.

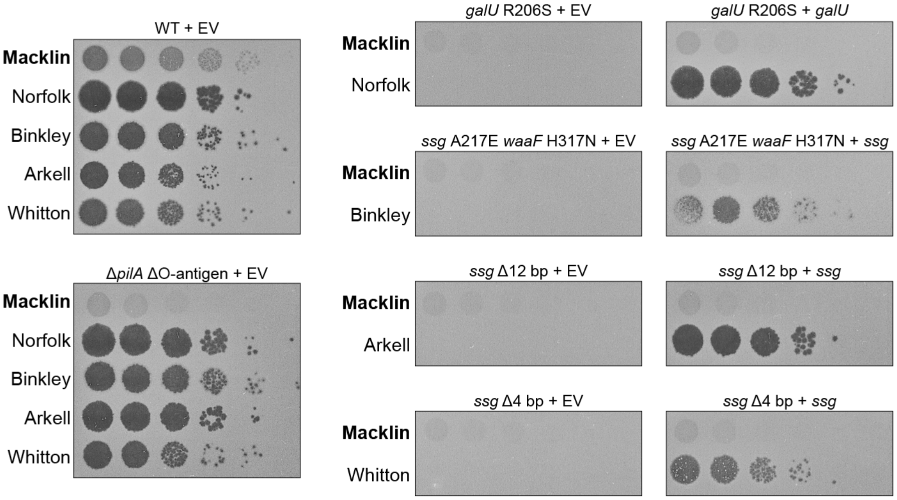


**Figure S2. Complementation restores phage susceptibility in spontaneous resistant isolates.** Plaque assays of Norfolk-, Binkley-, Arkell-, and Whitton-resistant isolates carrying an empty vector (EV) or the corresponding WT gene (*galU* for Norfolk; *ssg* for Binkley, Arkell, and Whitton). Each isolate was challenged with its selecting phage; Macklin served as a positive infection control. WT PAO1 and Δ*pilA* ΔO-antigen strains were also included as controls. Basal promoter expression without L-arabinose was sufficient for complementation. These assays generated the heat map in **Figure 2C**. Plaque assays are representative of two independent experiments.

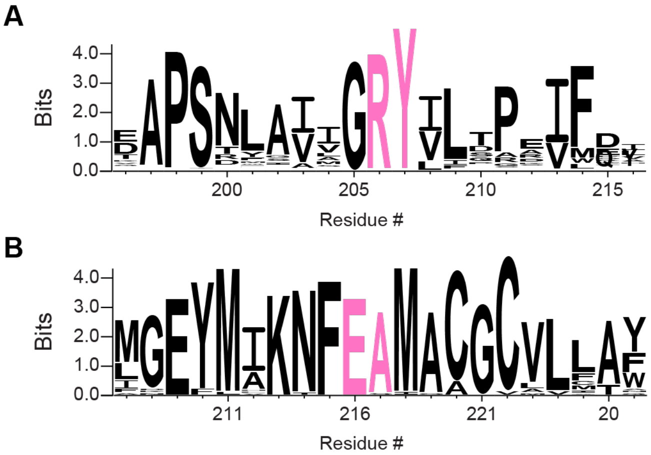


**Figure S3. GalU R206 and Ssg A217 are conserved within their respective protein families.** **A.** Amino acid sequence logo centred on GalU R206 (±10 residues) across 4,764 UDP-glucose pyrophosphorylase homologues. R206 is present in approximately 98% of sequences within a G-R-Y motif (residues 205–207). **B.** Amino acid sequence logo centred on Ssg A217 (±10 residues) across 35 Ssg homologues. A217 is present in 34 of 35 sequences, with no acidic residues at this position. Logos were generated using WebLogo (v3.9.0) (1). Residue numbering corresponds to *Pseudomonas aeruginosa* PAO1 GalU (UniProt Q9I291) and Ssg (UniProt Q9HUG4). Sequence identifiers and filtering summaries are provided in **Supplementary File F1**.

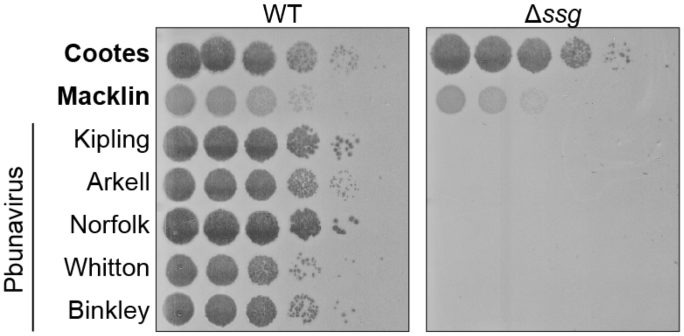


**Figure S4. Pbunavirus plaque formation on WT PAO1 and Δ*ssg*.** Plaque assays of Kipling, Arkell, Norfolk, Whitton, and Binkley on WT PAO1 and Δ*ssg*. Cootes, a T4P-dependent phage, and Macklin served as positive infection controls. All five Pbunaviruses formed plaques on WT PAO1 but failed to form detectable plaques on Δ*ssg*. Plaque assays are from one experiment.

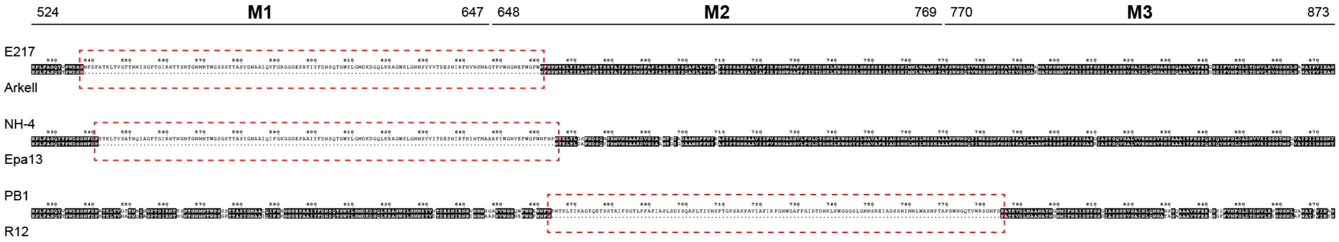


**Figure S5. Three shorter Pbunavirus tail-fibre proteins each lack one repeat module.**
Alignments of the shorter tail-fibre proteins Arkell (gp48), Epa13 (gp89), and R12 (gp09) with full-length homologues E217 (gp46), NH-4 (gp46), and PB1 (gp46), respectively, showing the highest-scoring configuration among alignments testing alternative module deletions. The displayed region spans Norfolk residues 524–873, with M1–M3 boundaries indicated above the alignments. Red dashed boxes highlight the missing regions: M1 in Arkell and Epa13, and M2 in R12. Each deletion spans approximately one module (121–123 amino acids). Alignments were generated using MAFFT (v7.526) (2) and visualized using ESPript (v3.2) (3). Module boundaries are provided in **Supplementary File F2**.

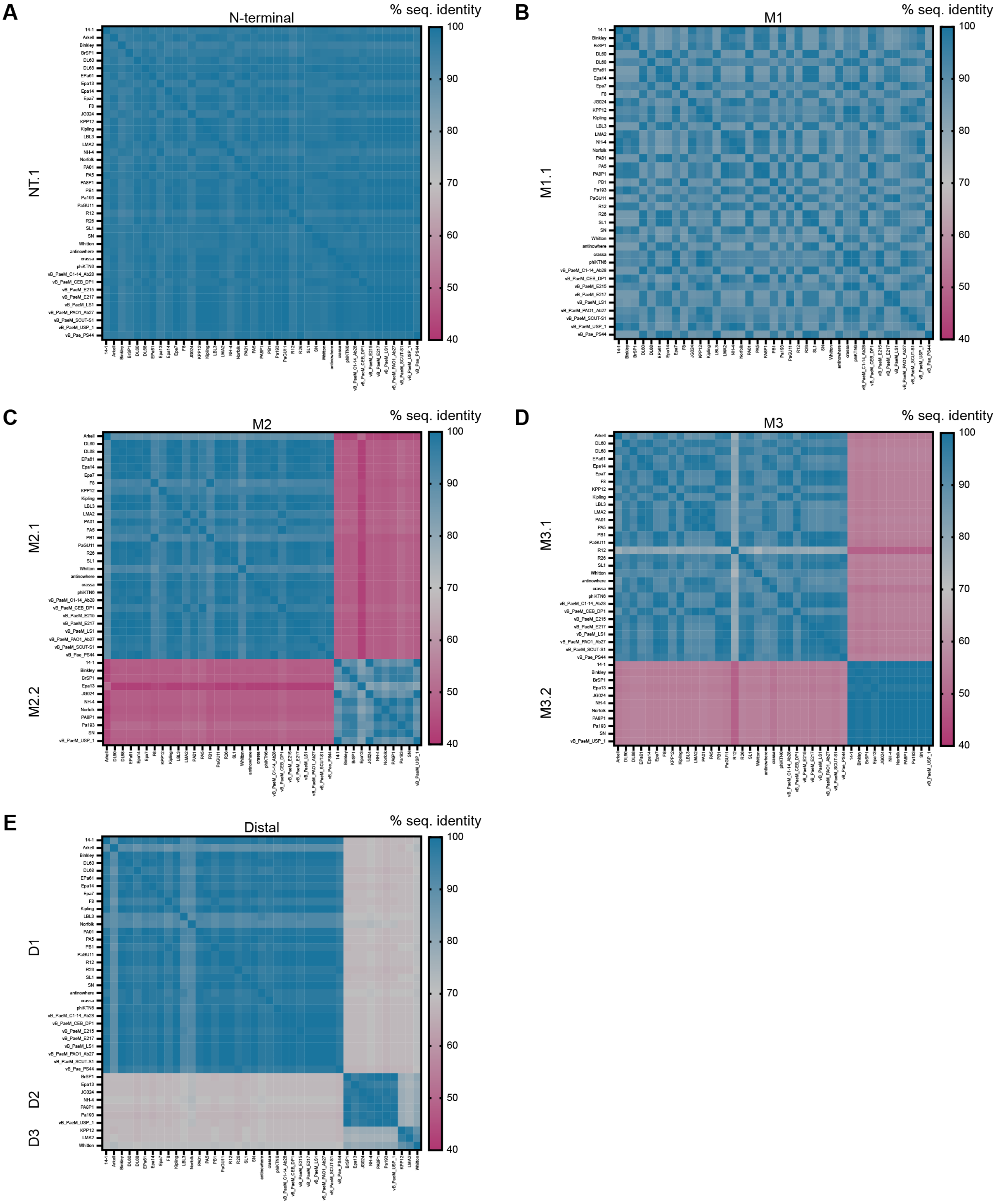


**Figure S6. Pairwise sequence identity defines distinct Pbunavirus tail-fibre sequence classes.** Heat maps of pairwise amino acid sequence identity among Pbunavirus tail-fibre proteins for **A.** the N-terminal region, **B.** M1, **C.** M2, **D.** M3, and **E.** the distal region. Sequence counts were 41, 39, 40, 41, and 41, respectively, reflecting differences in module presence. Colours indicate sequence identity from 40% (magenta) to 100% (blue). Sequence classes are indicated beside each heat map: NT.1, M1.1, M2.1–M2.2, M3.1–M3.2, and D1–D3. Clustering thresholds were defined from gaps in the pairwise identity distributions for M2 (66.4%), M3 (65.0%), and the distal region (83.1%); the N-terminal region and M1 each formed a single class. Pairwise identities were calculated using Biopython (v1.86) (4), and sequences were clustered using CD-HIT (v4.8.1) (5). Identity matrices are provided in **Supplementary File F2**.

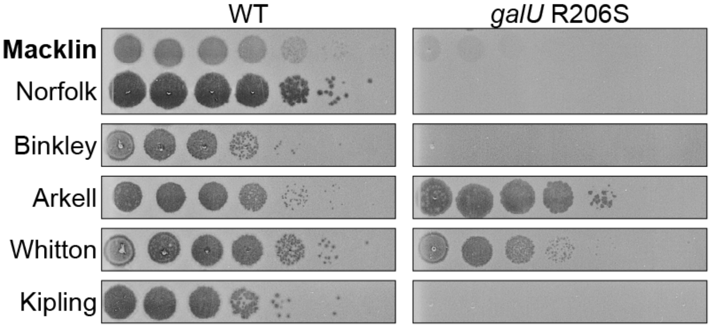


**Figure S7. Pbunavirus plaque formation on a spontaneous Norfolk-resistant *galU* R206S isolate.** Plaque assays of Norfolk, Binkley, Arkell, Whitton, and Kipling on WT PAO1 and the spontaneous Norfolk-resistant isolate carrying the *galU* R206S mutation. Arkell and Whitton formed plaques on the mutant, whereas Norfolk, Binkley, and Kipling did not. Macklin served as a positive infection control. These assays generated the heat map in **Figure 5E**. Plaque assays are representative of two independent experiments.

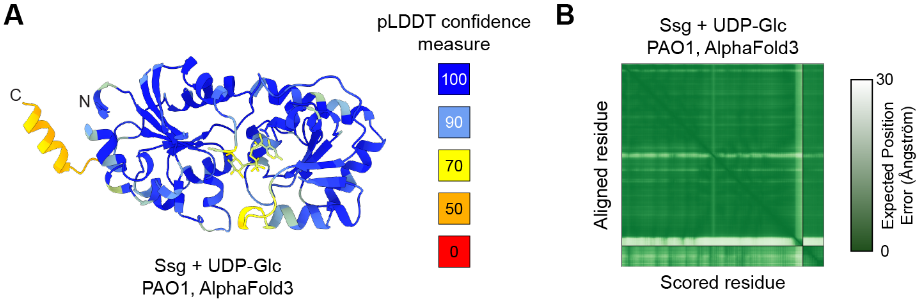


**Figure S8. Confidence metrics for the AlphaFold3 model of Ssg in complex with UDP-glucose. A.** AlphaFold3-predicted model of Ssg (UniProt Q9HUG4) in a 1:1 complex with UDP-glucose, coloured by per-residue predicted local distance difference test (pLDDT) scores (6). **B.** Predicted aligned error (PAE) plot for the same model. The predicted complex has an interface predicted template modeling (ipTM) score of 0.88. Models were visualized using UCSF ChimeraX (v1.7.1) (7). The corresponding surface representation is shown in **Figure 2E**.

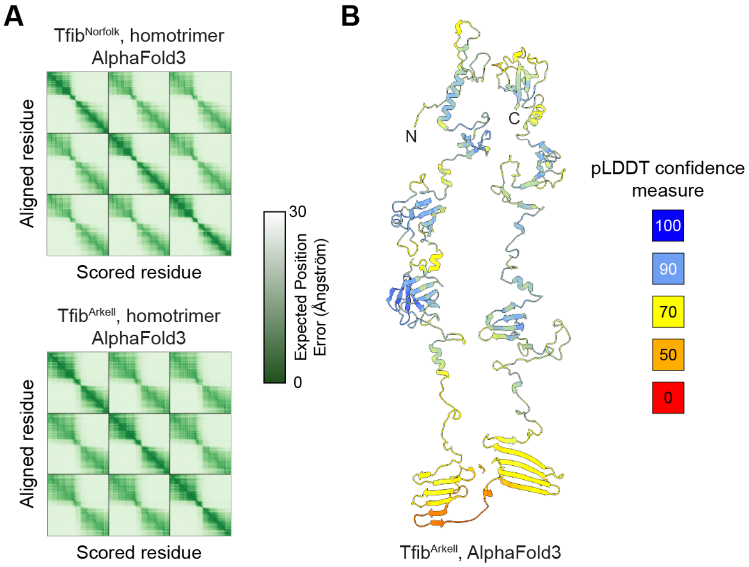


**Figure S9. Confidence metrics for AlphaFold3 models of the Norfolk and Arkell tail-fibre proteins. A.** PAE plots for the AlphaFold3-predicted homotrimers of Norfolk gp47 (top; ipTM=0.41; **Figure 5B**) and Arkell gp48 (bottom; ipTM=0.42; **Figure 6C**). **B.** AlphaFold3-predicted Arkell gp48 homotrimer coloured by pLDDT scores. The low ipTM scores indicate limited confidence in the predicted interchain arrangements. Models were visualized using UCSF ChimeraX (v1.7.1) (7).

#### SUPPLEMENTARY TABLES

**Supplementary Table S1. Mutations identified in spontaneous phage-resistant isolates.**

| Phage-resistant mutant | Genes | Mutation | Consequence for the protein |
| --- | --- | --- | --- |
| Ward-resistant mutant 1 | *fliI* | C→T; CAG→TAG | Q393* nonsense. Truncates FliI after residue 392 of 451 |
| Macklin-resistant mutant 1 | *fliA* | Δ1 bp (G); coding 476/720 nt | Frameshift at codon 159 of 239 |
| Norfolk-resistant mutant 1 | *galU* | C→A; CGC→AGC | R206S missense |
| Binkley-resistant mutant 1 | *ssg*<br>*waaF* | C→A; GCG→GAG<br>C→A; CAC→AAC | A217E missense<br>H317N missense |
| Arkell-resistant mutant 1 | *ssg* | Δ12 bp | Deletes coding nt 1–2 plus ~10 bp of upstream sequence, i.e. the annotated ATG and presumptive ribosome binding site |
| Whitton-resistant mutant 1 | *ssg* | Δ4 bp; coding 182–185/957 nt | Frameshift at codon 61 of 318 |

**Supplementary Table S2. Pairwise amino acid sequence identity among the three Norfolk tail-fibre repeat modules.**

| **Module** | **1** | **2** | **3** |
|---|---|---|---|
| **1** | - | 30.3 | 28.0 |
| **2** | 30.3 | - | 36.1 |
| **3** | 28.0 | 36.1 | - |

**Supplementary Table S3. Plasmids, bacterial strains, and bacteriophages used in this study.**

| **Plasmid/strain/phage** | **Characteristics** | **Source** |
|---|---|---|
| **Plasmids** | | |
| pBADGr | Arabinose-inducible complementation vector | (8) |
| pBADGr-*wzy* | pBADGr expressing PAO1 *wzy* | This work |
| pHERD30T | Arabinose-inducible complementation vector | (9) |
| pHERD30T-*ssg* | pHERD30T expressing PAO1 *ssg* | This work |
| pHERD30T-*galU* | pHERD30T expressing PAO1 *galU* | This work |
| ***E. coli* strains** | | |
| DH5α | $F^-$*φ80lacZΔM15 Δ(lacZYA-argF)U169 recA1 endA1 hsdR17(*$rk^-$*,* $mk^+$*) phoA supE44 thi-1 gyrA96 relA1 λ−* | Invitrogen |
| ***P. aeruginosa* strains** | | |
| PAO1 | WT | (10) |
| PAO1 + EV | WT carrying pBADGr/pHERD30T | (8) |
| PAO1 Δ*pilA* | Tn5-phoA insertion at base 163 in *pilA* | (10) |
| PAO1 Δ*fliC* | Deletion of *fliC* in PAO1 | (11) |
| PAO1 Δ*pilA* Δ*fliC* | Deletion of *fliC* in PAO1 Δ*pilA* | (11) |
| PAO1 Δ*wbpH* | Deletion of *wbpH* in PAO1 | (11) |
| PAO1 Δ*wzm* | Deletion of *wzm* in PAO1 | (11) |
| PAO1 Δ*pilA* Δ*wbpH* Δ*wzm* | Deletion of *wbpH* and *wzm* in PAO1 Δ*pilA* | (11) |

| | | |
|---|---|---|
| PAO1 Δ*pilA* Δ*wbpH* Δ*wzm* + EV | PAO1 Δ*pilA* Δ*wbpH* Δ*wzm* carrying pHERD30T | This work |
| PAO1 Δ*galU* | Deletion of *galU* in PAO1 | (11) |
| PAO1 Δ*galU* + EV | PAO1 Δ*galU* carrying pHERD30T | This work |
| PAO1 Δ*galU* + *galU* | PAO1 Δ*galU* complemented with pHERD30T-*galU* | This work |
| PAO1 Δ*ssg* | Deletion of *ssg* in PAO1 | (11) |
| PAO1 Δ*ssg* + EV | PAO1 Δ*ssg* carrying pHERD30T | This work |
| PAO1 Δ*ssg* + *ssg* | PAO1 Δ*ssg* complemented with pHERD30T-*ssg* | This work |
| PAO1 Δ*wzy* | FRT insertion in PAO1 *wzy* | (11) |
| PAO1 Δ*wzy* + EV | PAO1 Δ*wzy* carrying pBADGr | This work |
| PAO1 Δ*wzy* + *wzy* | PAO1 Δ*wzy* complemented with pBADGr-*wzy* | This work |
| Ward-resistant mutant | Spontaneous Ward-resistant isolate of PAO1 Δ*pilA* Δ*wbpH* Δ*wzm*; nonsense mutation in *fliI* (Q393*) | This work |
| Macklin-resistant mutant | Spontaneous Macklin-resistant isolate of PAO1 Δ*pilA* Δ*wbpH* Δ*wzm*; single-bp deletion in *fliA*, predicted to cause a frameshift | This work |
| Norfolk-resistant mutant | Spontaneous Norfolk-resistant isolate of PAO1 Δ*pilA* Δ*wbpH* Δ*wzm*; missense mutation in *galU* (R206S) | This work |
| *galU* R206S + EV | Norfolk-resistant isolate carrying pHERD30T | This work |
| *galU* R206S + *galU* | Norfolk-resistant isolate complemented with pHERD30T-*galU* | This work |
| Binkley-resistant mutant | Spontaneous Binkley-resistant isolate of PAO1 Δ*pilA* Δ*wbpH* Δ*wzm*; missense mutations in *ssg* (A217E) and *waaF* (H317N) | This work |
| *ssg* A217E *waaF* H317N + EV | Binkley-resistant isolate carrying pHERD30T | This work |

| | | |
|---|---|---|
| *ssg* A217E *waaF* H317N + *ssg* | Binkley-resistant isolate complemented with pHERD30T-*ssg* | This work |
| Arkell-resistant mutant | Spontaneous Arkell-resistant isolate of PAO1 Δ*pilA* Δ*wbpH* Δ*wzm*; 12-bp deletion spanning the annotated *ssg* start codon and adjacent upstream intergenic sequence | This work |
| *ssg* Δ12 bp + EV | Arkell-resistant isolate carrying pHERD30T | This work |
| *ssg* Δ12 bp + *ssg* | Arkell-resistant isolate complemented with pHERD30T-*ssg* | This work |
| Whitton-resistant mutant | Spontaneous Whitton-resistant isolate of PAO1 Δ*pilA* Δ*wbpH* Δ*wzm*; 4-bp deletion in the *ssg* coding sequence, predicted to cause a frameshift | This work |
| *ssg* Δ4 bp + EV | Whitton-resistant isolate carrying pHERD30T | This work |
| *ssg* Δ4 bp + *ssg* | Whitton-resistant isolate complemented with pHERD30T-*ssg* | This work |
| Bacteriophages | | |
| Cootes | dsDNA pilus-targeting bacteriophage; Kochitakasuvirus | (12) |
| D3 | dsDNA LPS-targeting bacteriophage; Detrevirus | (13) |
| Kipling | dsDNA LPS-targeting bacteriophage; Pbunavirus | (12) |
| Ward | dsDNA multi-receptor-targeting jumbo bacteriophage; Phikzvirus | This work |
| Macklin | dsDNA multi-receptor-targeting jumbo bacteriophage; Phikzvirus | (11) |
| Norfolk | dsDNA LPS-targeting bacteriophage; Pbunavirus | This work |
| Binkley | dsDNA LPS-targeting bacteriophage; Pbunavirus | This work |
| Arkell | dsDNA LPS-targeting bacteriophage; Pbunavirus | This work |
| Whitton | dsDNA LPS-targeting bacteriophage; Pbunavirus | This work |
| Arkell$^{C}$ 1 | Arkell isolate that produces clear plaques on PAO1 Δ*galU*; gp48 P466S mutation | This work |

| | | |
|---|---|---|
| $Arkell^C$ 2 | Arkell isolate that produces clear plaques on PAO1 Δ*galU*; gp48 P466S mutation | This work |
| $Arkell^T$ 1 | Arkell isolate that produces turbid plaques on PAO1 Δ*galU* | This work |
| $Arkell^T$ 2 | Arkell isolate that produces turbid plaques on PAO1 Δ*galU* | This work |

**Supplementary Table S4. Primers used in this study.**

| Gene | Forward (5’ → 3’) | Reverse (5’ → 3’) |
|---|---|---|
| *galU* | TTTTGAATTCCCATGTCGAAG<br>GATTCTCATGATCAAG | TTTTAAGCTTCTTCATCGGG<br>AACGGCG |
| *ssg* | TTTTGAATTCGAGGATGAAGG<br>TCTGATGAAAGTTCTG | TTTTAAGCTTTCAGGTAAAA<br>ATACGTCGCCAGG |
| *wzy* | TTTTGAATTCGACGGATGTAT<br>ATACTTGCTCGAGT | TTTTAAGCTTTCATAGAGTTT<br>TTCCTAAAGACATCTTGAG |

#### SUPPLEMENTARY REFERENCES


1. G. E. Crooks, G. Hon, J.-M. Chandonia, S. E. Brenner, WebLogo: A Sequence Logo Generator. *Genome Res.* **14**, 1188–1190 (2004).

2. K. Katoh, J. Rozewicki, K. D. Yamada, MAFFT online service: multiple sequence alignment, interactive sequence choice and visualization. *Brief. Bioinform.* **20**, 1160–1166 (2019).

3. X. Robert, P. Gouet, Deciphering key features in protein structures with the new ENDscript server. *Nucleic Acids Res.* **42**, W320–W324 (2014).

4. P. J. A. Cock, *et al.*, Biopython: freely available Python tools for computational molecular biology and bioinformatics. *Bioinformatics* **25**, 1422–1423 (2009).

5. W. Li, A. Godzik, Cd-hit: a fast program for clustering and comparing large sets of protein or nucleotide sequences. *Bioinformatics* **22**, 1658–1659 (2006).

6. J. Abramson, *et al.*, Accurate structure prediction of biomolecular interactions with AlphaFold 3. *Nature* **630**, 493–500 (2024).

7. E. C. Meng, *et al.*, UCSF ChimeraX: Tools for structure building and analysis. *Protein Sci.* **32**, e4792 (2023).

8. M. L. Asikyan, J. V. Kus, L. L. Burrows, Novel proteins that modulate type IV pilus retraction dynamics in *Pseudomonas aeruginosa*. *J. Bacteriol.* **190**, 7022–7034 (2008).

9. D. Qiu, F. H. Damron, T. Mima, H. P. Schweizer, H. D. Yu, PBAD-based shuttle vectors for functional analysis of toxic and highly regulated genes in *Pseudomonas* and *Burkholderia* spp. and other bacteria. *Appl. Environ. Microbiol.* **74**, 7422–7426 (2008).

10. M. A. Jacobs, *et al.*, Comprehensive transposon mutant library of *Pseudomonas aeruginosa*. *Proc. Natl. Acad. Sci.* **100**, 14339–14344 (2003).

11. V. N. Tran, T. S. Lahane, I. Qaderi, H. Harvey, L. L. Burrows, Identification and characterization of new *P. aeruginosa* phages using a surface receptor platform. [Preprint] (2026). Available at: https://www.biorxiv.org/content/10.64898/2026.11.06.764861v1 [Accessed 8 November 2026].

12. I. Qaderi, *et al.*, Structural diversification of phage tail fibers enables recognition of diverse type IV pili. *Proc. Natl. Acad. Sci.* **123**, e2626959123 (2026).

13. B. Holloway, J. Egan, M. Monk, Lysogeny in *Pseudomonas aeruginosa*. *Aust. J. Exp. Biol. Med. Sci.* **38**, 321–330 (1960).
